# Structure-Guided Design of a c-Src-Inspired Polypeptide Inhibitor Targeting KRas4B-G12D

**DOI:** 10.64898/2026.11.26.769561

**Authors:** Huixia Lu, Jordi Faraudo, Jordi Marti

**Affiliations:** Department of Physics, Universitat Politècnica de Catalunya-Barcelona Tech (UPC), 08034, Barcelona, Catalonia, Spain; Institut de Ciència de Materials de Barcelona (ICMAB-CSIC), Carrer dels Til·lers, 08193 Cerdanyola del Vallès, Spain

## Abstract

Kirsten rat sarcoma viral oncogene homolog (KRas) is among the most frequently mutated oncogenes in human cancers, so that its direct inhibition therefore remains a major therapeutic challenge. Here, we present a comprehensive computational investigation of a 41-residue chimeric polypeptide proposed as a potential binder of KRas4B-G12D. Our approach integrates conventional and enhanced-sampling techniques, molecular docking, extensive molecular dynamics simulations, binding free energy calculations, and per-residue energy decomposition analysis, amounting to a cumulative simulation time of 35.6 *µ*s. Our work revealed that the primary state of the polypeptide (State A) consistently preferred KRas4B-G12D over the wild-type counterpart, irrespective of the nucleotide state. Structural and energetic analyses indicate that this selectivity of the polypeptide arises mainly from interactions between its N-terminal region (residues 1-23) and the KRas switch regions, rather than through direct contact with residue 12. These findings support an indirect ensemble-mediated recognition mechanism, in which mutation-induced shifts in the KRas conformational landscape modulate polypeptide binding. By demonstrating how a chimeric polypeptide can distinguish a single-residue oncogenic mutation through conformational recognition, this work establishes a benchmark for a new generation of mutant-selective peptide therapeutics. These findings may inform future strategies for the design of therapeutic agents targeting KRas mutations, which remain a major challenge in oncology.

## Introduction

KRas (Kirsten Rat sarcoma virus) is one of the most frequently mutated oncogenes in human cancers.^1^ It was first discovered several decades ago as a human homolog of viral oncogenes found in rodents,^2–5^ and it belongs to the Ras family of GTPases that act as ”on/off” switches for cell growth and survival.^6^ Upon oncogenic mutation, KRas can become constitutively active, remaining predominantly in its GTP-bound state and promoting uncontrolled cell proliferation.^7^ It is particularly critical in some of the deadliest malignancies, where it is mutated in about 90% of pancreatic cancers,^8,9^ as well as in a high percentage of colorectal^10^ and lung cancers.^11^

For decades, KRas was considered ”undruggable”,^12^ but recent breakthroughs in targeted therapies have finally begun to overcome this barrier, making it a central focus of modern precision oncology. In particular, KRas-G12C is a specific point mutation in which the amino acid glycine is replaced by cysteine at codon 12, a change that accounts for approximately 20% of non-small cell lung cancer (NSCLC) cases^13^ and roughly 3% of colorectal carcinomas.^14^ The introduction of a cysteine residue at position 12 provides a unique opportunity for covalent targeting, which has enabled the development of selective inhibitors. KRas-G12C retains the ability to cycle between its active, GTP-bound, and inactive, GDP-bound, states. This conformational cycle can be exploited by inhibitors such as sotorasib^15^ and adagrasib,^16^ which covalently bind to the mutant cysteine residue and stabilize KRas-G12C in its inactive GDP-bound state, thereby inhibiting downstream oncogenic signaling. Recent results showed similar efficacy for the clinical use of these two drugs in the treatment of NSCLC.^17^

Targeting the KRas-G12D mutation has evolved significantly with the development of non-covalent salt-bridge inhibitors, tri-complex Ras inhibitors, and targeted protein degraders. Unlike G12C, the G12D mutation lacks a reactive cysteine residue and therefore requires novel chemistry. Based on the current state of research, several promising therapeutic candidates have emerged for targeting KRas-G12D: (1) Zoldonrasib is a covalent, RAS-selective inhibitor. In Phase 1 trials, it demonstrated an objective response rate (ORR) of approximately 61% in NSCLC and received breakthrough therapy designation from the

U.S. Food and Drug Administration (FDA) in early 2026;^18^ (2) Setidegrasib is a first-in-class protein degrader for which clinical data published in 2026^19^ showed a partial response rate of 36% in NSCLC and a median overall survival of 10.3 months in metastatic pancreatic cancer; (3) Daraxonrasib is a multi-Ras inhibitor showing an ORR of 47% in the treatment of pancreatic ductal adenocarcinoma;^20^ finally, (4) MRTX1133, first reported by Wang et al.,^21^ is a potent non-covalent inhibitor that exploits a salt-bridge interaction with the aspartic acid residue at position 12. However, its clinical development was halted before reaching Phase II, reportedly because of high pharmacokinetic variability and failure to meet key development thresholds.^22^

In parallel with the search for small-molecule inhibitors, and in order to overcome adaptive resistance, new combination strategies are currently under investigation. Among them, we can highlight the so called ”vertical inhibition”, which combines G12D inhibitors with EGFR inhibitors (e.g., cetuximab^23^) or SHP2/SOS1 inhibitors to block feedback reactivation.^24^ Other approaches are also being tested, such as “horizontal inhibition”, i.e. co-targeting the PI3K/AKT pathway to prevent survival-signaling bypass and ”immune modulation”,^25^ which combines G12D inhibition with PD-(L)1 inhibitors (e.g., Pembrolizumab) ^26^ to reverse the immunosuppressive tumor microenvironment.

Peptides are a natural fit for such transient protein-protein interaction surfaces that KRas functionality almost entirely rests: they can cover large, shallow interfaces, mimic helical or loop epitopes, and reach interactions inaccessible to small molecules.^27^ The earliest rational effort grafted the SOS1 helical hairpin that contacts the switch regions into hydrocarbon-stapled *α*-helices (SAH-SOS1), which bound KRas with nanomolar affinity, penetrated cells, and inhibited RAS-MAPK signaling across mutant backgrounds.^28^ This pan-RAS strategy has been continuously refined, with recent stapled inhibitors of the RAS-RAF interaction showing improved stability, cell permeability, and antitumor activity.^29^ More recent work combines mutagenesis-based remodeling with molecular dynamics (MD) simulations to rationally convert starting peptides into G12D inhibitors, ^30^ reflecting a shift from library selection toward structure-based design. The potential of computationally designed polypeptides, which combine antibody-like affinity with high stability and low-cost manufacturing, has recently been shown by Asada et al.^31^ and Berger et al.,^32^ the latter of whom reported minibinders able to inhibit therapeutic targets interleukin IL-23 and IL-17 in autoinflammatory diseases. Such treatments could offer more accessible alternatives to the more traditional monoclonal antibodies against cancer targets.

In this work, we report a detailed analysis of a 41-residue polypeptide, which we recently proposed to target KRas-G12D.^33^ We employed an integrated computational strategy combining molecular docking, conventional and enhanced-sampling molecular dynamics simulations, binding free energy calculations, and per-residue energy decomposition analysis. This workflow was designed to characterize the structural and conformational properties of the polypeptide, assess its dynamic stability, and elucidate the key energetic contributions governing molecular recognition and binding specificity of the polypeptide-KRas complexes. The results obtained from these complementary approaches are discussed below.

## Results and discussion

### Conserved helical domain of the polypeptide

As shown in Figure 1A, a 41-amino-acid peptide was proposed in our previous work^33^ as a candidate scaffold for the future design of chimeric peptide inhibitors capable of selectively targeting oncogenic KRas in its active state. Building on this work, we further investigated the conformational landscape of this peptide and characterized its binding preferences for WT and G12D-mutant KRas4B. Four initial structures of the polypeptide (Structure 1-4 in Figure 1B) were considered, each solvated in a physiological solution containing 0.15 M NaCl and used to initialize an independent replica system. Structural alignment of Structures 2-4 reveals a high degree of structural similarity, highlighting conserved features that may contribute to Src-KRas-G12D interactions. This observation provides a structural basis for the rational design of chimeric peptides targeting oncogenic KRas-G12D.

**Figure 1:**
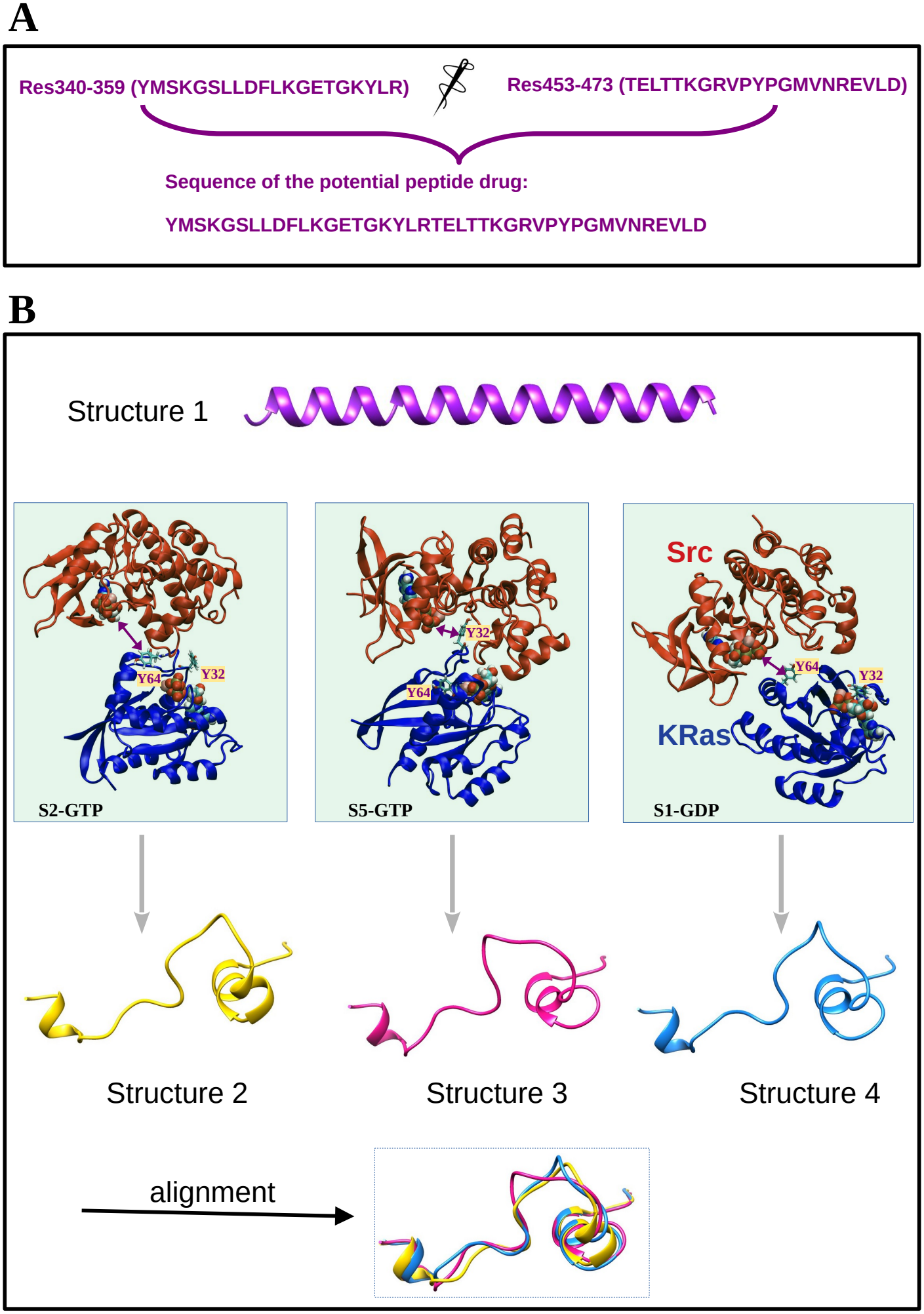
A: Sequences of the two c-Src kinase domains that show distinct interactions with KRas4B-G12D, as reported previously.^33^ Based on this, we propose a candidate peptide (“polypeptide”) that might selectively target KRas4B. B: a helical structure (Structure 1) generated using UCSF Chimera,^34^ alongside three configurations of the polypeptide (Structures 2-4) derived from Src-KRas complexes. S2-GTP, S5-GTP, and S1-GDP correspond to representative structures of the S2 and S5 macrostates of GTP-bound KRas4B-G12D, and the S1 macrostate of GDP-bound KRas4B-G12D, respectively.^33^

Upon completion of the four independent MD simulations, yielding a total of 6 *µ*s of aggregate sampling, the collected trajectories were subjected to principal component analysis (PCA).^35^ The results are summarized in Figure 2. PCA is a statistical technique used to reduce the dimensionality of data while retaining as much variance as possible. It works by transforming the original variables into a new set of uncorrelated variables called principal components (PCs), which are ordered by the amount of variance they capture (for a review, see Ref.^35^).

**Figure 2:**
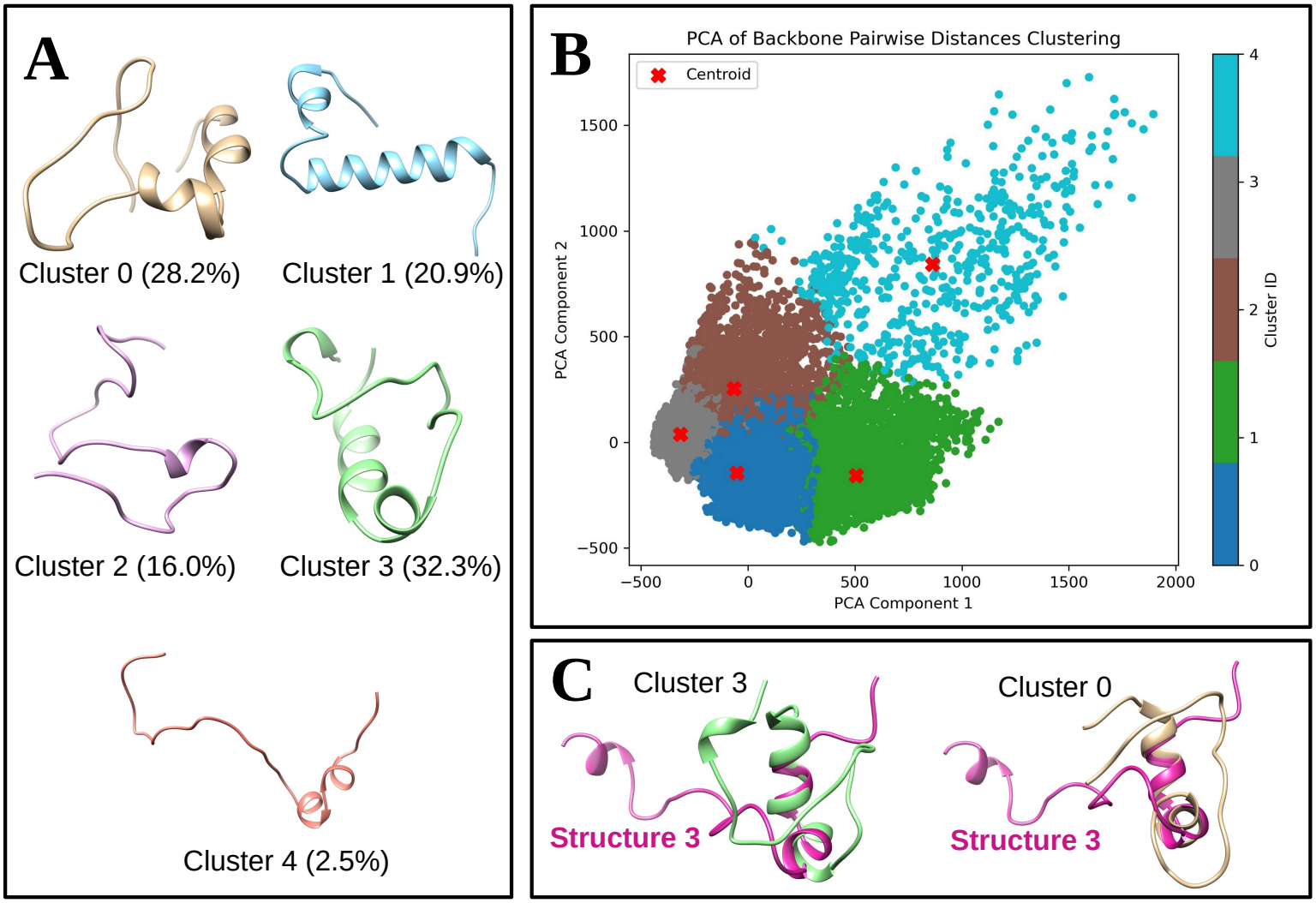
A: Five representative structures and their corresponding PCA-derived state densities. B: spatial distribution of all clusters. C: allignment of the two most populated clusters (Clusters 3 and 0) superimposed on Structure 3 (Figure 1).

Figure 2A shows five representative structures extracted from the density centers of the five clusters, together with their corresponding PCA-derived state densities. Their spatial distributions are presented in Figure 2B. Notably, most representative structures extracted from the conventional MD simulations retain a well-defined helical conformation over a specific segment of the polypeptide, suggesting an intrinsic propensity to preserve this secondary structure within residues 6-18. This observation is further illustrated in Figure 2C, where the two most populated clusters (Clusters 3 and 0) are superimposed onto Structure 3 (Figure 1B). Both clusters exhibit a high degree of structural similarity within the helical region of the polypeptide (residues 6-18).

These observations raise an important question: will the helical conformation adopted by residues 6-18 be intrinsically stable and retained in the most thermodynamically favorable conformations of the polypeptide? Since conventional MD simulations may not adequately sample the full conformational landscape or establish the relative thermodynamic stability of different conformations, we subsequently employed well-tempered metadynamics (WT-MetaD) to enhance conformational sampling, explore the conformational landscape, and identify the most thermodynamically favorable states of the polypeptide.

### Investigation the structural stability of the helical domain of the polypeptide

WT-MetaD enhances the exploration of conformational space by applying a history-dependent bias potential. Consequently, the simulation can sample conformations that are rarely visited during conventional molecular dynamics. Two distance collective variables (d1 and d2, see section ”Methods” for details) were used in this work to explore the conformational space of the polypeptide. The convergence of the free energy calculations was carefully assessed, as demonstrated in Figures S1-S3 of the ”Supporting Information” (SI). In addition, the secondary structure distribution of the polypeptide, quantified as the percentage of each secondary structure element over the entire trajectory, provides insight into its structural behavior across the conformational ensemble sampled during enhanced-sampling simulations. The secondary-structure content of the polypeptide was determined using the STRIDE plugin ^36^ within VMD. As shown in Figure 3, the polypeptide exhibits reversible folding and unfolding transitions, with its helical and *β*-strand contents fluctuating between 0 and approximately 50%. In particular, we observe reversible transitions between folded conformations, with helicity of up to 34.2%, and unfolded states, in which helicity drops to 0%. These findings suggest that the WT-MetaD simulations adequately sampled the targeted conformational space, successfully capturing transitions between folded and unfolded states.

**Figure 3:**
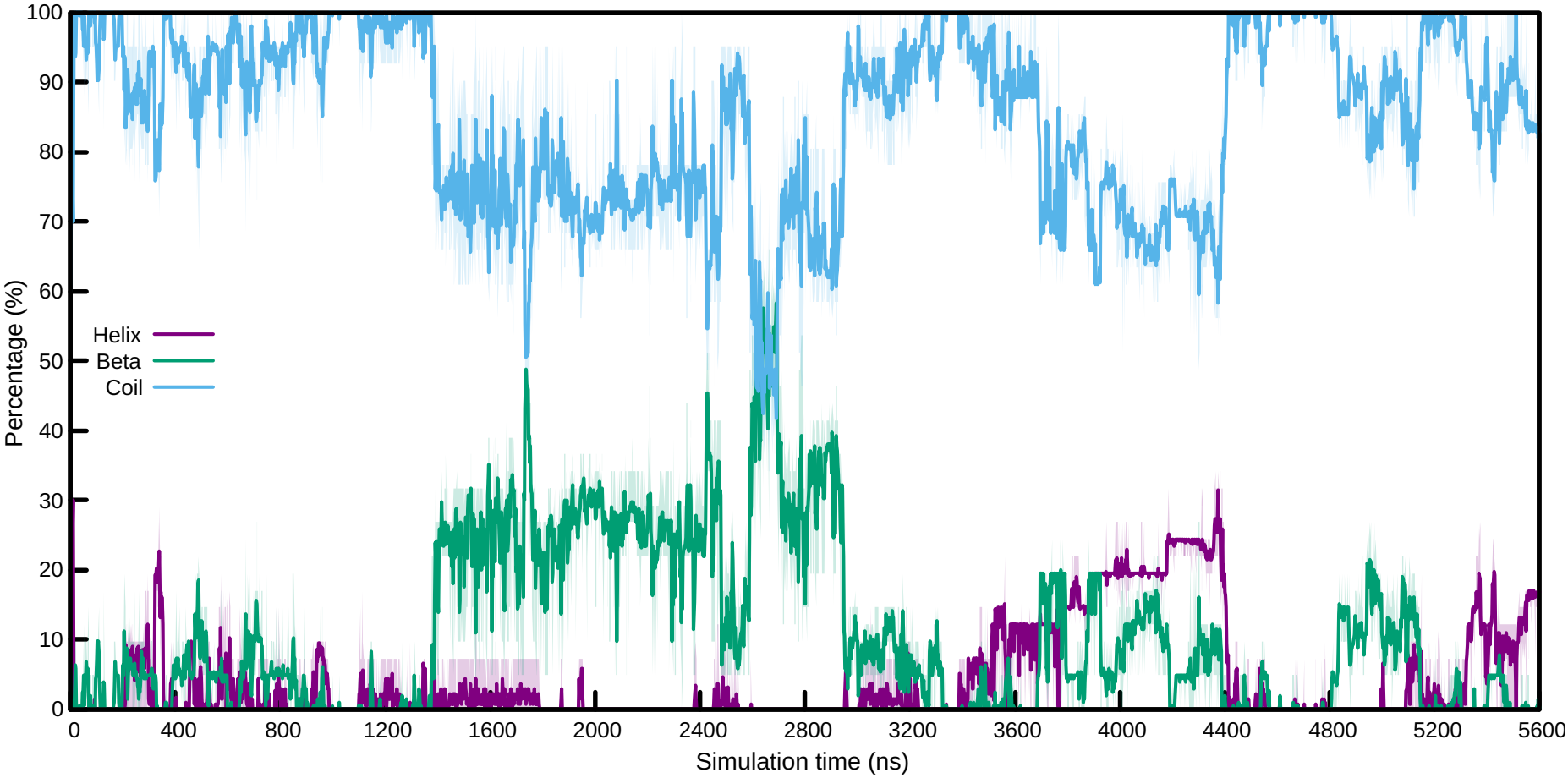
Time evolution of the secondary structure percentage of helix, *β*-strand, and coil of the polypeptide over the entire WT-MetaD simulation. Solid lines represent the averaged secondary structure percentages over every 10 consecutive data points, while the shaded regions indicate the corresponding minimum-maximum fluctuations.

The free energy landscape in Figure 4A shows three energy basins. Representative structures (States A and C) are shown in Figure 4B; they were extracted from the WT-MetaD trajectory (5.6 *µ*s in total). State A is the dominant metastable conformational state, whereas State C is a nearby, shallower metastable state. The transition from State A to State C involves a substantial rearrangement of the polypeptide, owing to partial refolding of residues 7-12. No dominant cluster emerged when frames were extracted from basin B, indicating that basin B is not a distinct metastable region but most likely a substate or fluctuation distinguished from State A mainly by CV d2. Table 1 summarizes the free energy barriers along the minimum free energy path (MFEP), while the corresponding coordinates of the MFEP segments connecting basins A and C are provided in Table S1 of the SI. A shorter transition half-life reflects faster kinetic intercanversion between states, leading to lower accumulation in individual state populations. The substantially shorter transition half-life for the C-to-A transition compared with that for the A-to-C transition indicates much faster kinetics in the C-to-A direction. This kinetic asymmetry suggests that conformers associated with basin A are more highly populated than those associated with basin C under equilibrium conditions.

**Figure 4:**
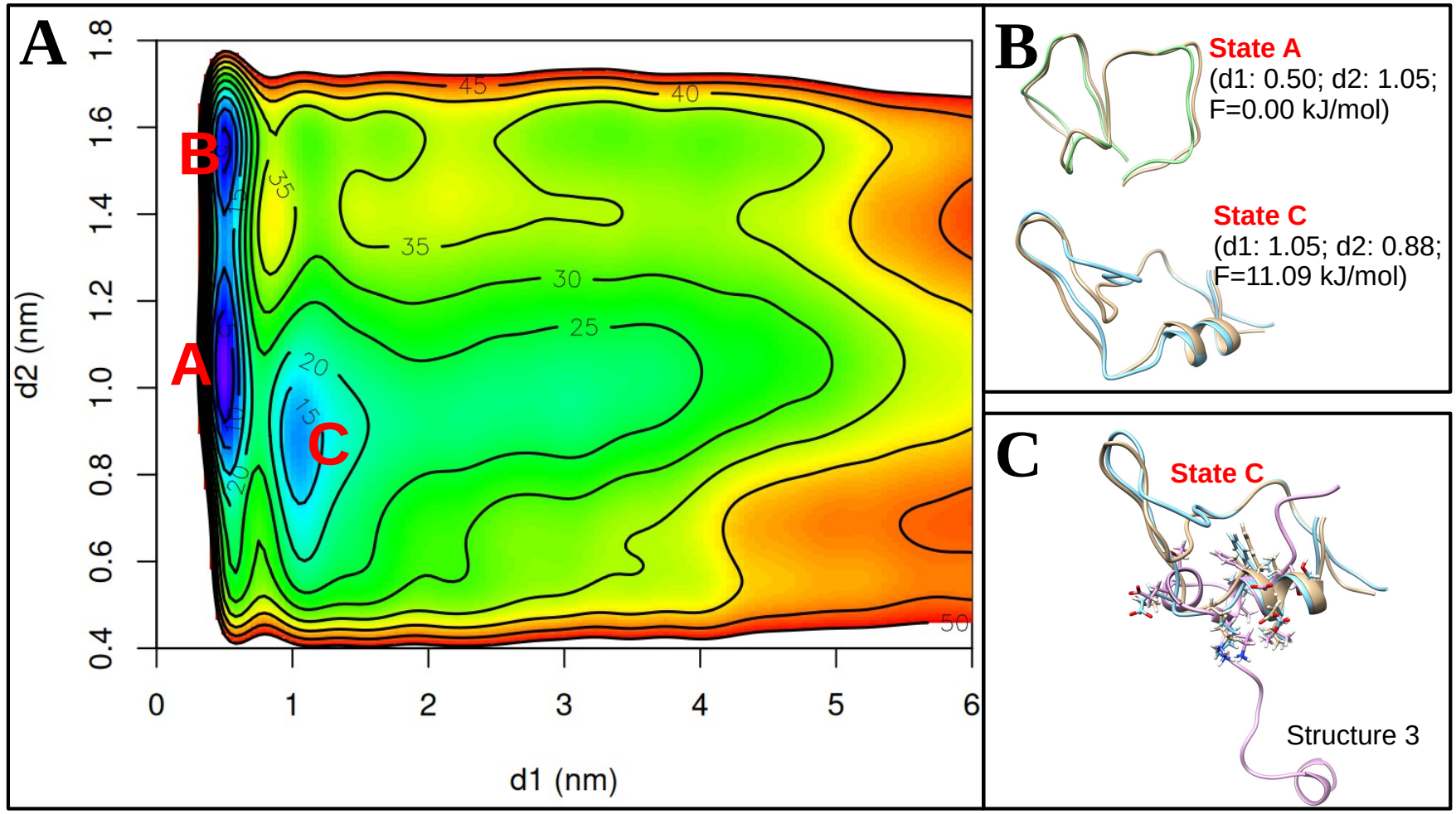
Free energy surface F(d1, d2) (kJ/mol), revealing three basins ’A’-’C’ (Panel A). Panel B displays the representative structures of basins ’A’ and ’C’. Panel C shows Structure 3 (Figure 1) superimposed to the structure of basin ’C’, demonstrating good alignment within the helical domain of the polypeptide (residues 7-12), with side chains shown in licorice representation.

**Table 1:** Free energy barriers (ΔF in kJ/mol) between basins along the minimal free energy path and their transition half-lives (ps), as predicted by the nudged elastic band method^37^ using the classical Eyring-Polanyi equation of chemical kinetics,^38^ with a transmission coefficient assumed to be 1.

| State transition | ΔF (kJ/mol) | Transition half-life (ps) |
|---|---|---|
| A to C | 17.11 | 108.85 |
| C to A | 6.02 | 1.24 |

### Selective binding behavior of the polypeptide to KRas4B

We employed flexible molecular docking using HADDOCK2.4 (High Ambiguity Driven biomolecular DOCKing),^39^ followed by MD simulations, to investigate the potential preferential binding of the polypeptide to oncogenic KRas4B-G12D relative to its WT counterpart. The results of the docking calculations are summarized in Tables 2 and 3.

**Table 2:**
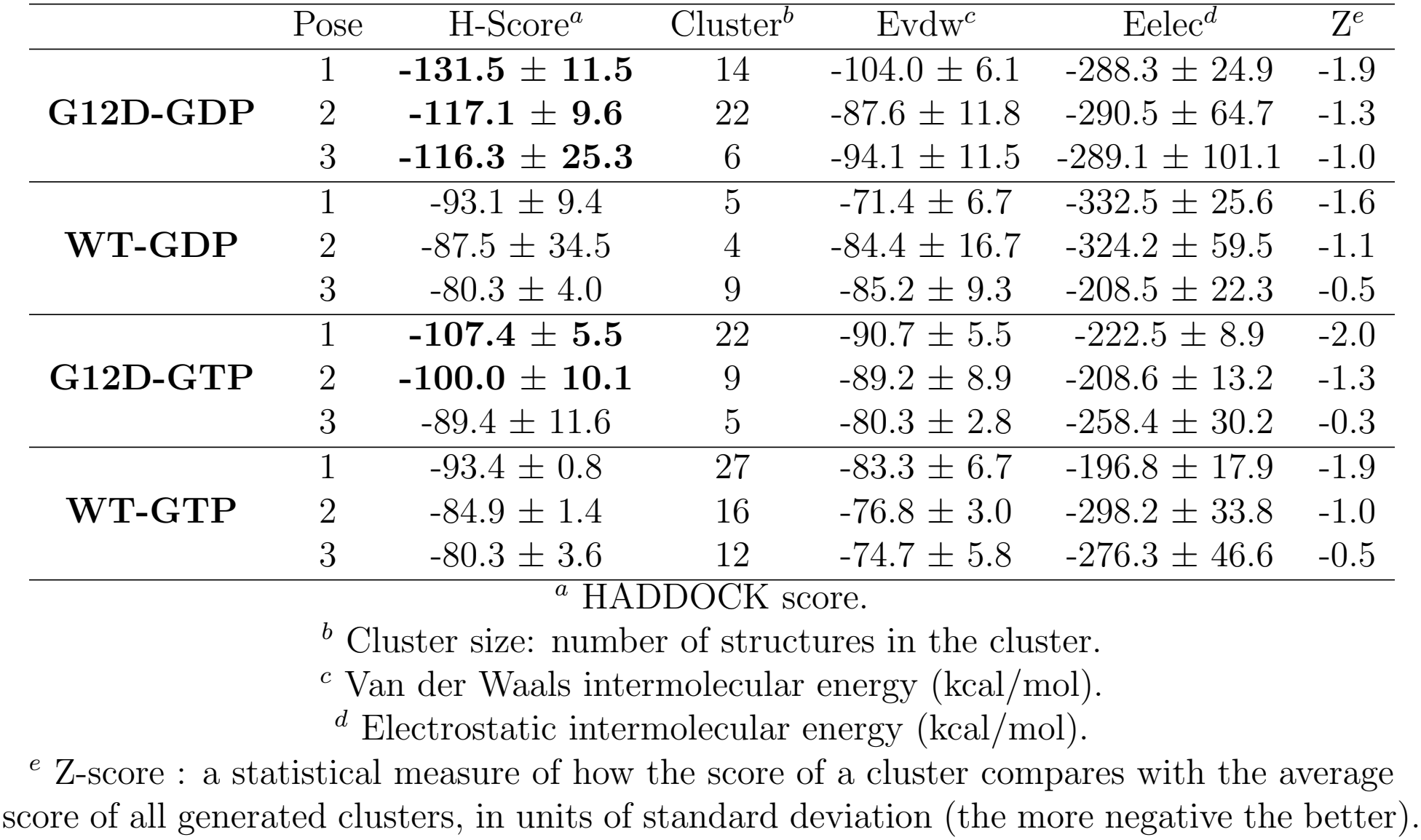
Key HADDOCK metrics for the top three docking poses of the complexes between state A of the polypeptide and G12D-mutant or WT KRas4B in both nucleotide-bound forms. Data are presented as mean *±* standard error, H-scores greater than 100 in absolute value are highlighted in bold.

**Table 3:** Key HADDOCK metrics for the top three docking poses of the complexes between state C of the polypeptide and G12D-mutant or WT KRas4B in both nucleotide-bound forms. Data are presented as mean *±* standard error, H-scores greater than 100 in absolute value are highlighted in bold.

|  | Pose | H-Score<sup>*a*</sup> | Cluster<sup>*b*</sup> | Evdw<sup>*c*</sup> | Eelec<sup>*d*</sup> | Z<sup>*e*</sup> |
|---|---|---|---|---|---|---|
| **G12D-GDP** | 1 | **-102.9 ± 14.2** | 7 | -73.5 ± 11.7 | -393.7 ± 59.9 | -1.3 |
|  | 2 | -96.9 ± 3.7 | 35 | -76.5 ± 8.8 | -283.5 ± 48.2 | -1.1 |
|  | 3 | -95.2 ± 12.2 | 20 | -92.5 ± 6.4 | -232.6 ± 44.3 | -1.0 |
| **WT-GDP** | 1 | -99.3 ± 4.0 | 16 | -83.1 ± 4.0 | -310.3 ± 55.8 | -1.0 |
|  | 2 | -95.1 ± 2.7 | 7 | -76.0 ± 9.3 | -345.9 ± 42.6 | -1.2 |
|  | 3 | -89.0 ± 11.7 | 10 | -86.5 ± 2.8 | -215.4 ± 34.1 | -0.8 |
| **G12D-GTP** | 1 | **-115.6 ± 1.5** | 27 | -79.9 ± 10.5 | -372.4 ± 34.1 | -1.8 |
|  | 2 | **-108.8 ± 5.8** | 31 | -104.2 ± 4.5 | -172.8 ± 23.0 | -1.4 |
|  | 3 | **-105.1 ± 9.4** | 8 | -86.3 ± 5.6 | -262.8 ± 20.5 | -1.1 |
| **WT-GTP** | 1 | **-106.2 ± 23.8** | 4 | -88.9 ± 5.9 | -266.9 ± 62.1 | -1.6 |
|  | 2 | **-101.6 ± 4.1** | 5 | -65.8 ± 4.4 | -358.4 ± 8.2 | -1.2 |
|  | 3 | -96.5 ± 6.9 | 30 | -90.5 ± 8.8 | -191.3 ± 11.3 | -0.9 |

As shown in Table 2, the predominant conformational state A of the polypeptide exhibits a clear preference for binding to G12D-mutant KRas4B, as indicated by more negative H-scores, larger cluster populations, and more negative Z-scores, regardless of the nucleotide-bound state. In contrast, as summarized in Table 3, state C does not exhibit a clear difference in binding propensity between the WT and G12D-mutant KRas4B.

To validate the binding affinity of the complexes obtained from docking, we solvated the top three poses of states A and C of the polypeptide in complex with G12D-mutated and wild-type KRas4B, each in its GDP- and GTP-bound forms, resulting in a total of eight systems. The superimposed structures of the three poses for each system are presented in Figure S4 of the SI, which also highlights the differences in the polypeptide backbone root mean square deviation (RMSD) after alignment of each complex to the backbone atoms of KRas. Each pose was subjected to 1 *µ*s production run following minimization and equilibration. In total, we accumulated 24 *µ*s of trajectories for the eight systems (three poses each), comprising polypeptide-bound G12D-mutant and WT KRas4B in their respective nucleotide-bound states.

We first examined the time evolution of the polypeptide secondary structure across all independent simulation replicas, with the results presented in Figures S5-S6 of the SI. Notably, conformational state C largely retains its helical structure within residues 7-12 (Figure 4C) in most simulations, whereas state A exhibits substantially greater structural disorder, consistent with its initially less ordered conformation. The RMSD profiles of the polypeptide (Figure S7 of the SI) were then calculated after aligning the KRas backbone to the initial reference structure of each complex, in order to monitor the positional stability and conformational dynamics of the polypeptide relative to KRas throughout the simulations. As shown in Figures S7A and S7B, polypeptide conformational state A exhibits relatively higher RMSD values and greater fluctuations in most WT KRas4B systems than in the corresponding G12D-mutant systems. These observations suggest reduced binding stability and a greater propensity for the polypeptide to deviate from its initial binding pose in the WT KRas4B systems. In contrast, conformational state C (Figures S7C and S7D) shows no clear preference for either WT or G12D-mutant KRas4B, as reflected by relatively high RMSD values and substantial fluctuations in both cases.

The evolution of the polypeptide-KRas4B interface was further investigated by calculating the solvent-accessible surface area (SASA), to quantify changes in the buried contact area throughout the MD simulations. As shown in Figures 5A and B, the polypeptide-bound WT KRas4B systems, in both nucleotide-bound states, exhibit substantial fluctuations in the interfacial area, with values occasionally approaching 0 nm^2^, suggesting transient dissociation of the polypeptide from the binding interface. In contrast, the corresponding G12D-mutant KRas4B systems maintain interfacial areas predominantly in the range of 8-14 nm^2^ throughout the simulations, indicating a more persistent protein-protein interface. These observations further support the preferential binding of polypeptide conformational state A to G12D-mutant KRas4B over its WT counterpart. Conversely, as shown in Figures 5C and D, conformational state C exhibits no apparent binding preference between WT and G12D-mutant KRas4B, consistent with the RMSD analysis.

**Figure 5:**
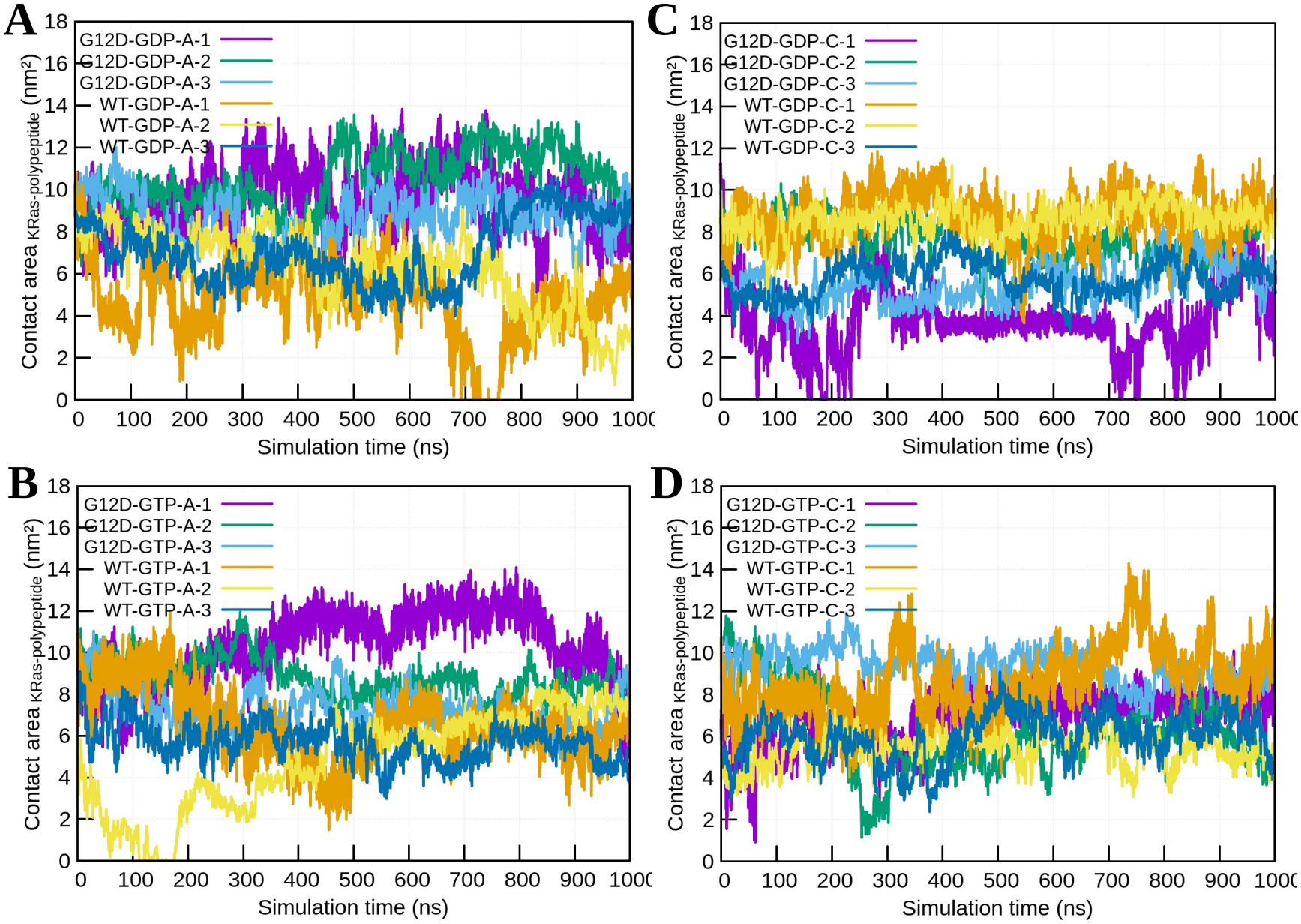
The contact surface area between the polypeptide and KRas in all cases.

To obtain quantitative and mechanistic insight, we estimated the binding free energies between KRas4B and the polypeptide using MM/PBSA calculations. Eight MD systems, spanning different mutation and nucleotide states, were analyzed with gmx_MMPBSA (v.1.6.4),^40^ which is based on MMPBSA.py (v.16.0),^41^ to perform end-state free energy calculations. The resulting free energy profiles are presented in Figures S8-S9 of the SI, while the corresponding average values are summarized in Table4. As is widely recognized, MM-PB/GBSA calculations are subject to systematic biases that can lead to overestimation of absolute binding free energies.^42^ Owing to the inherent approximations of these methods, ^40^ the calculated binding free energies should be interpreted as estimates rather than quantitatively accurate thermodynamic quantities. Accordingly, in the present study, the time-dependent binding free energies (Δ*G_bind_*) between the polypeptide and KRas are used exclusively for comparative purposes, providing a means to monitor relative changes in binding energies throughout the simulation rather than to quantify absolute binding affinities.

The binding energy reported in Table 4 represents the average estimated binding energy across the analyzed MD simulation frames, whereas the standard deviation (SD) reflects the variability in binding energy among individual snapshots. Only the robust average binding energy of each system, calculated across the three independent replicas, is considered when determining the binding preference of the polypeptide for KRas-G12D versus WT KRas. This is the rationale for considering three independent replicas rather than relying on a single system to assess the difference in binding energies between KRas4B-G12D and wild-type KRas4B. As summarized in Table 4, polypeptide state A exhibits a clear preference for binding to KRas4B-G12D over wild-type KRas4B in both GDP- and GTP-bound forms, as indicated by the calculated ΔΔ*G* values of -17.59 and -26.82 kcal/mol, respectively. In contrast, state C displays a relative preference for WT KRas4B over the G12D mutant, as reflected by the comparatively smaller, positive ΔΔ*G* values of 6.26 and 7.65 kcal/mol for the GDP- and GTP-bound forms, respectively. Nevertheless, the magnitude of this energetic preference is substantially smaller than that observed for state A, which is the most stable conformational state of the polypeptide.

**Table 4:**
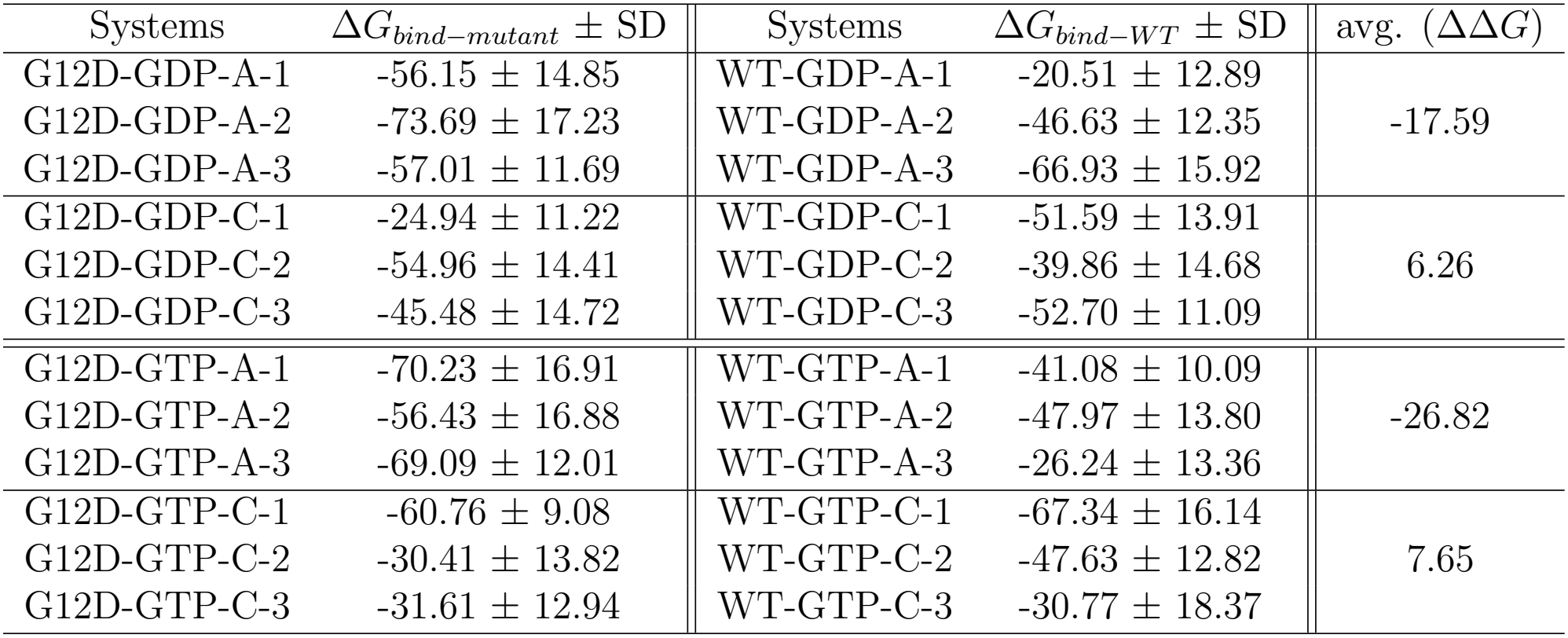
Estimated binding free energies (in kcal/mol) between KRas4B and the polypeptide for the eight systems. The robust average binding-energy difference is defined as avg. ΔΔ*G* = avg. Δ*G_bind−mutant_* -avg. Δ*G_bind−WT_*, where the standard deviation is not included in the ΔΔ*G* calculation; *mutant* and *WT* refer to G12D-mutant and wild-type KRas, respectively. SD denotes the standard deviation, calculated by propagation of uncertainty.^43^

### Characterization of hotspot residues at the polypeptide-KRas interface

As summarized in Table 4, MM/PBSA calculations based on three independent replicas reveal distinct and opposing binding preferences for the two polypeptide conformational states: state A preferentially binds G12D-mutant KRas4B, whereas state C slightly favors WT KRas4B. These preferences are consistently observed across both nucleotide-bound states. To pinpoint stabilizing or destabilizing hotspots of the polypeptide-KRas complexes, we perfomed a per-residue decomposition analysis, which breaks down the total binding free energy (Δ*G*_bind_) into individual contributions from each amino acid residue. The consensus hotspots identified across the three poses for each system are summarized in Table 5. The per-residue energy decomposition analysis further indicates that the primary polypeptide state (state A) interacts preferently with the switch regions of KRas-G12D compared with WT KRas, as evidenced by the larger number of polypeptide residues contributing to the binding interface. In contrast, state C exhibits no apparent preference for either KRas variant. Interestingly, for State A interacting with KRas-G12D, most of the consensus hotspots identified in Table 5 are residues that, in the free polypeptide structure, form intramolecular hydrogen bonds (HBs) through their side chains. These residues include Lys12, Glu14, Lys17, Arg37, Glu38, and Asp41 (highlighted in green in Figure S10 of the SI). This overlap is not observed for State C, suggesting distinct conformational and interaction properties with

**Table 5:**
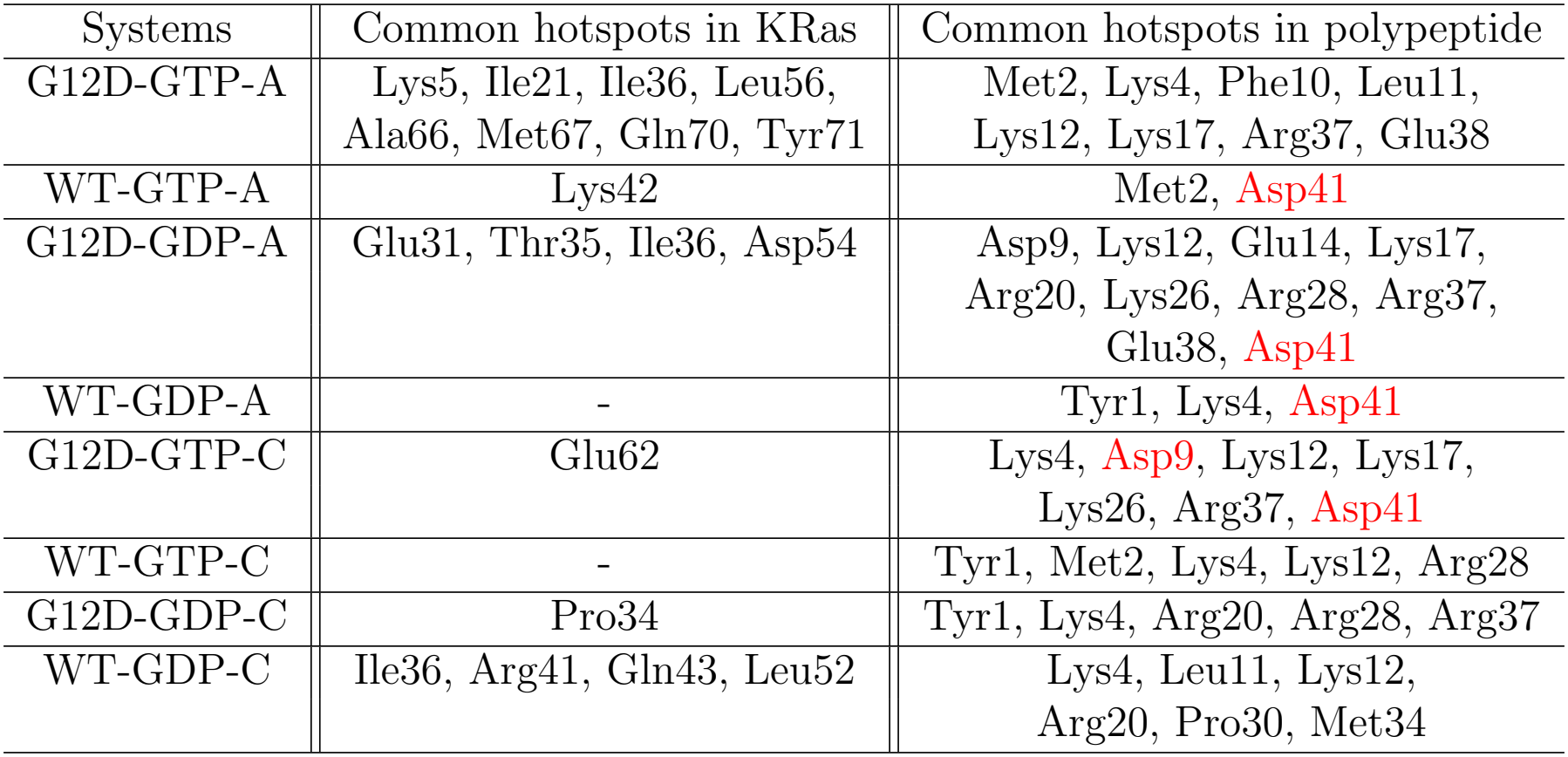
Consensus hotspots at the polypeptide-KRas interface, identified by per-residue energy decomposition analysis across the three top-ranked poses. Destabilizing hotspots are highlighted in red.

| Systems | Common hotspots in KRas | Common hotspots in polypeptide |
|---|---|---|
| G12D-GTP-A | Lys5, Ile21, Ile36, Leu56, Ala66, Met67, Gln70, Tyr71 | Met2, Lys4, Phe10, Leu11, Lys12, Lys17, Arg37, Glu38 |
| WT-GTP-A | Lys42 | Met2, Asp41 |
| G12D-GDP-A | Glu31, Thr35, Ile36, Asp54 | Asp9, Lys12, Glu14, Lys17, Arg20, Lys26, Arg28, Arg37, Glu38, Asp41 |
| WT-GDP-A | - | Tyr1, Lys4, Asp41 |
| G12D-GTP-C | Glu62 | Lys4, Asp9, Lys12, Lys17, Lys26, Arg37, Asp41 |
| WT-GTP-C | - | Tyr1, Met2, Lys4, Lys12, Arg28 |
| G12D-GDP-C | Pro34 | Tyr1, Lys4, Arg20, Arg28, Arg37 |
| WT-GDP-C | Ile36, Arg41, Gln43, Leu52 | Lys4, Leu11, Lys12, Arg20, Pro30, Met34 |

KRas between the two polypeptide states. These findings suggest that State A undergoes structural adaptation upon binding to KRas-G12D, potentially involving the disruption or rearrangement of its pre-existing intramolecular HB network. Such conformational reorganization may facilitate the formation of favorable intermolecular interactions with the switch regions (residues 28-40 and 60-76) of KRas-G12D and could contribute to its preferential recognition of the conformational ensemble induced by the G12D mutation, relative to WT KRas.

Notably, the observed selectivity does not appear to originate from direct interactions with residue 12, as this residue was not identified as a significant contributor to the binding energetics. Instead, the preferential recognition of KRas-G12D by state A appears to be mediated primarily by interactions with the surrounding switch regions, and not by direct engagement of the mutated residue. These findings support an indirect, ensemble-mediated recognition mechanism in which mutation-induced remodeling of the conformational landscape of the KRas switch regions modulates ligand recognition.

In contrast to residues exhibiting negative energy contributions, which generally favor complex stabilization, two polypeptide residues, Asp9 and Asp41 (highlighted in red in Table 5), display positive contributions to the overall binding free energy, suggesting that they may act as destabilizing hotspots by opposing KRas-polypeptide association. The identification of these unfavorable energetic contributions provides further insight into the molecular determinants governing binding stability and highlights specific residues that may modulate the intermolecular interaction network. Notably, these findings suggest that removing Asp9 and, especially, Asp41 in the design of new KRas-G12D-binding peptides could improve binding affinity by eliminating an unfavorable energetic contribution, thereby providing a rational direction for further peptide optimization.

To further characterize and independently validate the predominant interfacial residues involved in polypeptide-KRas recognition, we calculated the heavy-atom contact maps for WT KRas and KRas-G12D in both GDP- and GTP-bound states using an 8 Å distance cutoff. The corresponding results are presented in Figure S11 of the SI. We then extracted the average per-residue contact probabilities for both proteins (Figure 6). The results reveal that the polypeptide, particularly its N-terminal region (residues 1-23, blue boxes in Figures 6A,B), displays a marked preference for interacting with the switch regions of KRas-G12D (Figures 6E,F) over those of WT KRas, irrespective of the nucleotide-bound state. This interaction pattern is consistent with our previous findings, which identified a specific region of the c-Src kinase domain as a key determinant of KRas macrostate recognition.^33^ In contrast, polypeptide state C does not exhibit a clear binding preference for KRas-G12D over WT KRas (Figures 6C,D and G,H). Notably, the observation for state C differs from the trend suggested by the number of consensus hotspots identified through per-residue energy decomposition analysis (Tables 4-5), highlighting the importance of considering complementary structural and energetic descriptors when characterizing protein-protein recognition.

**Figure 6:**
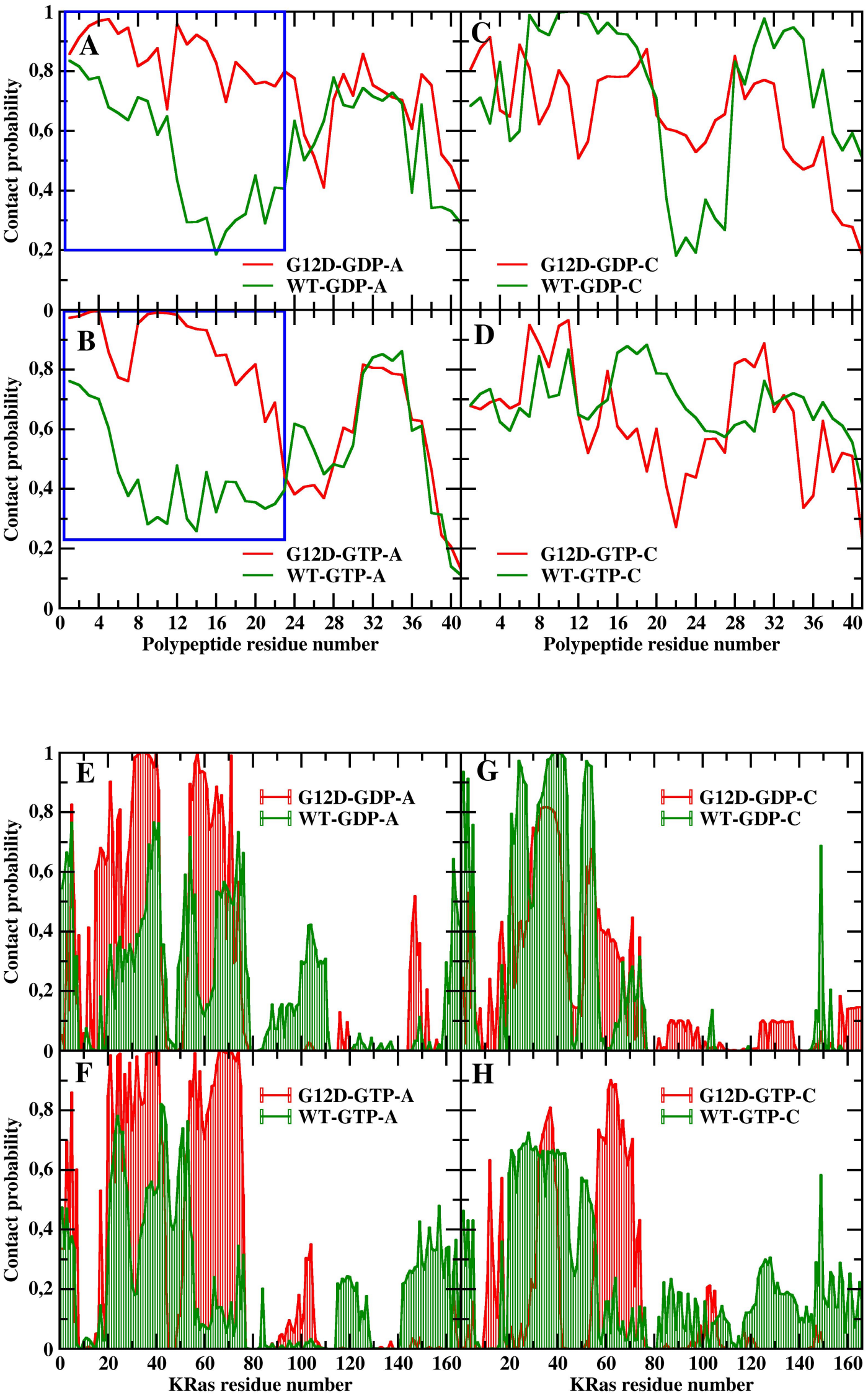
Average per-residue contact probabilities for the polypeptide (A-D) and KRas (E-H), computed from three pooled trajectories corresponding to the final 500 ns of each replica, yielding a total of 1500 ns per system. Residues 1-23 is highlighted using blue boxes for G12D-mutant systems.

Taken together, these findings suggest that the polypeptide may represent a promising candidate for selectively targeting the KRas4B-G12D mutant in both GDP- and GTP-bound states. However, further experimental validation will be required to establish its binding selectivity and inhibitory potential.

## Conclusion

In this work, we present a comprehensive multiscale computational investigation of a 41-residue polypeptide proposed as an inhibitor of KRas4B-G12D, a clinically relevant oncogenic variant that remains an important therapeutic challenge. By integrating extensive atomistic MD simulations, well-tempered metadynamics, molecular docking, subsequent MD-based validation, and complementary structural and energetic analyses, we characterized the conformational landscape of the polypeptide and investigated its molecular recognition of WT and G12D-mutant KRas4B in their GDP- and GTP-bound states.

Our simulations revealed two distinct low-energy conformational states of the polypeptide, highlighting its intrinsic structural flexibility and the importance of conformational selection in determining KRas recognition. The structural and energetic analyses revealed distinct recognition patterns for the two polypeptide states: state A interacts preferentially with KRas4B-G12D over WT KRas4B, consistently in both nucleotide-bound states, whereas state C displays no clear structural preference for either variant. Notably, the preferential recognition associated with state A appears to be mediated primarily by interactions with the KRas switch regions (residues 28-40 and 60-76), rather than through direct engagement of the mutated residue 12. In particular, the enhanced interactions involving the N-terminal region of the polypeptide (residues 1-23) indicate an important contribution of this region to the stabilization of the protein–protein interface. Taken together, these observations point to an indirect, ensemble-mediated recognition mechanism arising from mutation-induced changes in the conformational landscape of KRas. Per-residue energy decomposition analysis further identified Asp41 as the most significant potential destabilizing hotspot, owing to its unfavorable contribution to the calculated binding energetics. These findings suggest that removing or replacing Asp41 could provide a rational strategy for improving polypeptide-KRas interactions through structure-guided optimization.

Overall, our findings provide an atomistic framework for understanding the conformational determinants of polypeptide recognition by KRas4B and identify state A as a promising structural template for the development of peptide-based inhibitors with preferential recognition of KRas4B-G12D over WT KRas4B. The preferential interaction pattern exhibited by this state, together with the contribution of the N-terminal region of the polypeptide and the identification of potentially destabilizing residues, provides specific molecular insights to guide future peptide optimization. Although the calculated energetic differences should be interpreted qualitatively in light of the known limitations of MM/PBSA, the agreement between complementary structural and energetic analyses lends support to the proposed recognition mechanism.

These findings advance our understanding of how conformational plasticity and mutation-induced structural remodeling shape protein-protein recognition. More broadly, they underscore the importance of considering conformational ensembles, rather than relying solely on static structural representations or direct interactions with the mutated residue, when investigating mutation-dependent molecular recognition and designing peptide-based therapeutic strategies. Ultimately, experimental validation will be essential to establish the binding selectivity, inhibitory activity, and therapeutic potential of this polypeptide.

## Methods

### System preparation and conventional MD simulations

To investigate the structural stability of the polypeptide, we first solvated the four structures in a box of aqueous NaCl solution at a concentration of 150 mM. All systems were generated using the CHARMM-GUI solution builder,^44–46^ and the CHARMM36m force field^47^ was adopted for molecular interactions. The N- and C-termini of the polypeptide were set as NH_3_^+^ and COO*^−^* groups, respectively. All-atom MD simulations were conducted using the GROMACS-2023.3 software.^48^ The system was minimized for 20000 steps, followed by two 500 ps equilibrium runs in the NVT ensemble with gradually reducing harmonic constraints. Production runs were performed in the NPT ensemble. Velocity rescaling with a stochastic term (v-rescale)^49^ with the time constant 1.0 ps, was used for temperature coupling (310.15 K), and exponential relaxation pressure coupling (C-rescale) with time constant 5.0 ps, was used for the pressure coupling (1 bar). Periodic boundary conditions (PBC) were applied in the three directions of space. All bonds involving hydrogen atoms were constrained, while the remaining bond lengths and angles were allowed to fluctuate. The time step was of 2 fs, and frames were saved every 50 ps. Each system was simulated for 1.5 *µ*s, yielding a total of 6 *µ*s of production trajectories for subsequent analysis.

### Advanced sampling: Well-tempered metadynamics

The enhanced-sampling method WT-MetaD was used to explore a broader configurational space of the polypeptide. Structure 3 in Figure 1 was chosen as the starting system for the WT-MetaD simulation. The WT-MetaD simulations were performed using the PLUMED plugin (version 2.10.0) implemented in the GROMACS package (version 2025.2).^50–52^ Two distance collective variables (CV) were used in this case, as in previous work; ^53,54^ see Figure 7.

**Figure 7:**
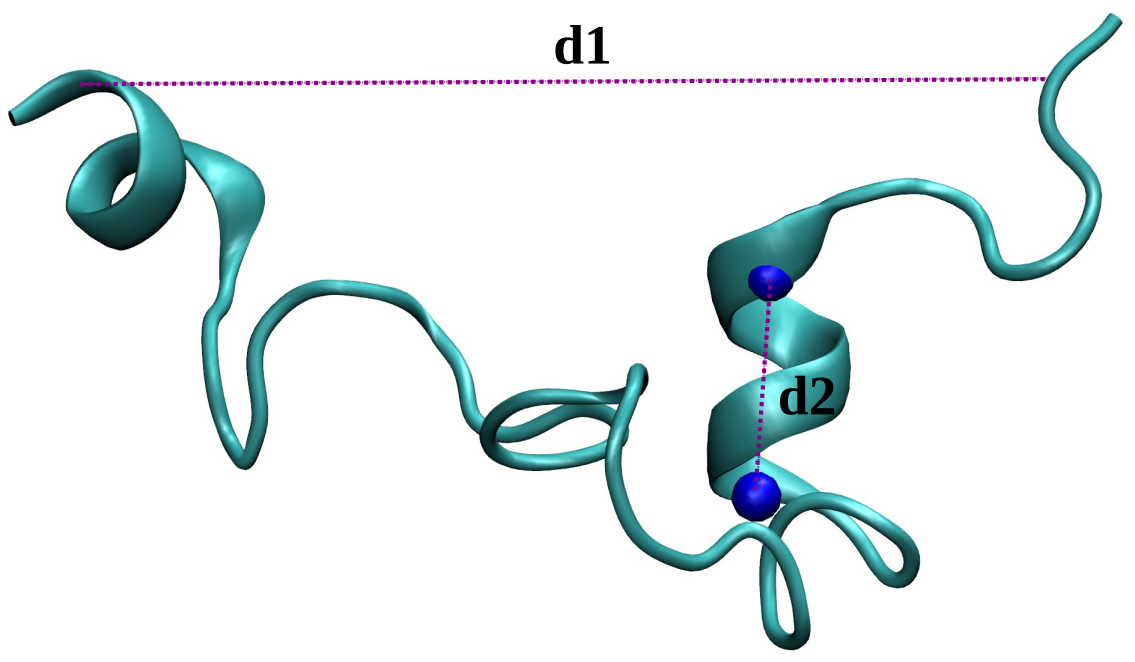
Illustration of the two collective variables (d1 and d2). d1: Cartesian distance between the centers of heavy atoms of the first and last two residues; d2: distance between the C atoms of residues 7 and 12 within the helical domain of the polypeptide.

The main parameters of the WT-MetaD simulation are reported in Table 6. More details, including analysis of the convergence of the well-tempered metadynamics simulations (Figures S1-S3), can be found in the SI.

**Table 6:**
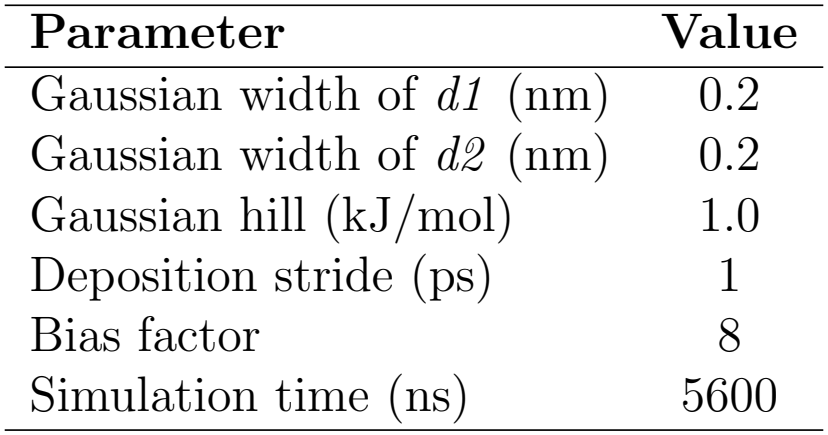
WT-MetaD simulation parameters used in this work.

| **Parameter** | **Value** |
|---|---|
| Gaussian width of *d1* (nm) | 0.2 |
| Gaussian width of *d2* (nm) | 0.2 |
| Gaussian hill (kJ/mol) | 1.0 |
| Deposition stride (ps) | 1 |
| Bias factor | 8 |
| Simulation time (ns) | 5600 |

### KRas4B-polypeptide docking simulations

HADDOCK v2.4^39^ is a docking tool that allows flexible docking. The polypeptide was docked to the most stable S5 macrostates of GTP/GDP-bound KRas4B-G12D obtained from a Markov state model analysis of 34 *µ*s of simulation runs^33^ and to the well-equilibrated structures of wild-type GTP/GDP-bound KRas4B from our previous work.^55,56^ Docking calculations were run on the HADDOCK2.4 web server. ^57^ Residues 21-70 of wild-type and G12D-mutant KRas4B were selected as the active binding region, since they primarily mediate interactions with Src (based on Figure 7 of our previous work ^33^), as well as with other upstream regulators and inhibitors of KRas. ^58,59^ Accordingly, all residues of the polypeptide were defined as its active binding sites. Residues neighboring the active residues were classified as passive, based on their spatial relationship in the structure. The docking protocol consisted of rigid body minimization, followed by semi-flexible refinement and a final short molecular dynamics simulation in explicit water. All other parameters for the docking simulations were consistent with those reported in our previous work.^33^

### Binding energies estimation

Binding energies were estimated using the Cpptraj package from AmberTools22^60^ and the standard Poisson-Boltzmann (PBSA) implicit solvent model, with a salt concentration of 150 mM and a temperature of 310 K. The General Amber Force Field and other default parameters for MM/PBSA calculations were applied. The gmx_MMPBSA package was used to analyze the final 500 ns of each trajectory (10,000 frames), with energy decomposition performed independently for each frame of the complex. In the MM/PBSA calculations, the KRas4B-nucleotide-Mg complex was defined as the receptor, while the polypeptide was treated as the ligand, thereby accounting for all relevant components that may influence the binding energy estimation for each system.

### Data analysis and visualization

To explore the stable structures that the polypeptide can adopt during the molecular dynamics simulations, we carried out cluster analysis using the atomic coordinates of the backbone atoms, applying Principal Component Analysis.^61^ The analysis was performed using the scikit-learn^62^ and MDAnalysis Python libraries.^63,64^ The representative structures of all clusters were subsequently extracted from to the cluster centroids for further structural characterization and visualization. The R-package metadynminer^65^ was used to analyze results of the WT-MetaD simulations, such as to calculate the free energy surface and find the energetic minima. ^65^ In this study, metadynminer was specifically employed to reconstruct the free energy surface using the fast bias-sum algorithm and to compute the minimum free energy paths with the nudged elastic band method. ^66^ The *neb* function of metadynminer also estimates the half-lives of these states ^66^ using the classical Eyring-Polanyi equation of chemical kinetics,^38^ assuming a transmission coefficient of 1. We also computed the one-dimensional free energy profiles F(*d*_1_) and F(*d*_2_) (where *d*_1_ and *d*_2_ are the CVs) by thermally averaging over all contributions from *d*_2_ and *d*_1_ respectively, in the full free energy surface F(*d*_1_,*d*_2_), following the approach adopted in our previous studies. ^53,54^ The software VMD^67^ and UCSF Chimera v1.17^34^ were used for visualization and analysis.

## Data availability

The raw data and analysis scripts that support the findings of this study are available in the corresponding repository of Github: https://github.com/HuixiaLuScienceRocks/Selective_Polypeptide_Inhibitor,^68^ and Zenodo: https://doi.org/10.5281/zenodo.24566570. The repositories contain essential files and corresponding results of standard MD, WT-MetaD simulations, docking analysis, and essential files for running binding energy calculation, etc.

## Author Contributions

Huixia Lu: Writing - original draft, Writing - review & editing, Visualization, Validation, Software, Methodology, Investigation, Formal analysis, Conceptualization.

Jordi Faraudo: Writing - original draft, Writing - review & editing, Resources, Funding acquisition, Conceptualization.

Jordi Marti: Writing - original draft, Writing - review & editing, Resources, Funding acquisition, Conceptualization.

## Declaration of competing interest

The authors declare that they have no known competing financial interests or personal relationships that could have appeared to influence the work reported in this paper.

## Acknowledgement

This work was supported by grants PID-2024-157478NB-C32 and PID2024-157478NB-C33 funded by MCIN/AEI/10.13-039/5011000-11033 and the ”Severo Ochoa” grant CEX2023-001263-S for Centers of Excellence awarded to ICMAB-CSIC. J.M. thanks the *Generalitat de Catalunya* for the support through the grant *Grup de Recerca SGR-Cat2021 Condensed, Complex and Quantum Matter Group* reference 2021SGR-01411 and the Universitat Politècnica de Catalunya-BarcelonaTech through the funding AGRUPS. We also acknowledge access to computational resources on the MareNostrum5 supercomputer and the technical support provided by the Barcelona Supercomputing Center (BSC) under projects RES-BCV-2024-2-0006 and RES-BCV-2025-3-0010.

## Supporting Information Available

Supplementary figures and further information:

Figures S1-S3 present the time evolution of the Gaussian height H, the free energy profiles along one CV at different simulation times, and the average error in the free energy profile, respectively, for assessing the convergence of the WT-MetaD simulations performed in this work. The coordinates along the minimum free energy path connecting basins ’A’ and ’C’ (Figure 4A) are provided in Table S1. Figures S4-S9 present the three top-ranked binding poses of the polypeptide-KRas complexes predicted by HADDOCK2.4, the time evolution of the polypeptide secondary structure, the RMSD profiles, and the binding energy estimates between the different KRas4B states and the polypeptide. The hydrogen-bonds in the free polypeptide structures of States A and C are shown in Figure S10. Figure S11 illustrates the heavy-atom contact map, highlighting the time-averaged interactions between KRas and the polypeptide.

## Notes

### Competing Interest Statement

The authors have declared no competing interest.

### Summary of Updates

In this version we have corrected some typos and rephrased certain parts of the main text to increase the quality of the current work.

## References

(1) Singhal, A.; Li, B. T.; O’Reilly, E. M. Targeting KRAS in cancer. Nature medicine 2024, 30, 969–983.

(2) Harvey, J. An unidentified virus which causes the rapid production of tumours in mice. Nature 1964, 204, 1104–1105.

(3) Kirsten, W.; Mayer, L. A. Morphologic responses to a murine erythroblastosis virus. Journal of the National Cancer Institute 1967, 39, 311–335.

(4) Tsuchida, N.; Uesugi, S. Structure and functions of the Kirsten murine sarcoma virus genome: molecular cloning of biologically active Kirsten murine sarcoma virus DNA. Journal of virology 1981, 38, 720–727.

(5) Tsuchida, N.; Ryder, T.; Ohtsubo, E. Nucleotide sequence of the oncogene encoding the p21 transforming protein of Kirsten murine sarcoma virus. Science 1982, 217, 937–939.

(6) Vetter, I. R.; Wittinghofer, A. The guanine nucleotide-binding switch in three dimensions. Science 2001, 294, 1299–1304.

(7) Pylayeva-Gupta, Y.; Grabocka, E.; Bar-Sagi, D. RAS oncogenes: weaving a tumorigenic web. Nature Reviews Cancer 2011, 11, 761–774.

(8) Bryant, K. L.; Mancias, J. D.; Kimmelman, A. C.; Der, C. J. KRAS: feeding pancreatic cancer proliferation. Trends in biochemical sciences 2014, 39, 91–100.

(9) Buscail, L.; Bournet, B.; Cordelier, P. Role of oncogenic KRAS in the diagnosis, prognosis and treatment of pancreatic cancer. Nature reviews Gastroenterology & hepatology 2020, 17, 153–168.

(10) Meng, M.; Zhong, K.; Jiang, T.; Liu, Z.; Kwan, H. Y.; Su, T. The current understanding on the impact of KRAS on colorectal cancer. Biomedicine & pharmacotherapy 2021, 140, 111717.

(11) Karachaliou, N.; Mayo, C.; Costa, C.; Magrí, I.; Gimenez-Capitan, A.; Molina-Vila, M. A.; Rosell, R. KRAS mutations in lung cancer. Clinical lung cancer 2013, 14, 205–214.

(12) Moore, A. R.; Rosenberg, S. C.; McCormick, F.; Malek, S. RAS-targeted therapies: is the undruggable drugged? Nature reviews Drug discovery 2020, 19, 533–552.

(13) Addeo, A.; Banna, G. L.; Friedlaender, A. KRAS G12C mutations in NSCLC: from target to resistance. Cancers 2021, 13, 2541.

(14) Qunaj, L.; May, M. S.; Neugut, A. I.; Herzberg, B. O. Prognostic and therapeutic impact of the KRAS G12C mutation in colorectal cancer. Frontiers in Oncology 2023, 13, 1252516.

(15) Blair, H. A. Sotorasib: first approval. Drugs 2021, 81, 1573–1579.

(16) Dhillon, S. Adagrasib: first approval. Drugs 2023, 83, 275–285.

(17) Peng, T.-R.; Wu, T.-W.; Yi, T.-Y.; Wu, A.-J. Comparative efficacy of adagrasib and sotorasib in KRAS G12C-mutant NSCLC: insights from pivotal trials. Cancers 2024, 16, 3676.

(18) He, X.; Jiang, X.; Shi, W.; Qin, L.; Wang, T.; Jiao, Z. KRASG12D inhibition enhances macrophage-mediated anti-tumor immunity via STING activation. Cancer Research 2026, 86, 2566–2566.

(19) Park, W.; Kasi, A.; Spira, A. I.; Paz-Ares Rodríguez, L.; Herzberg, B. O.; Pelster, M. S.; Tolcher, A. W.; Kuboki, Y.; Kitano, S.; Shoji, H.; others Setidegrasib in Advanced Non–Small-Cell Lung Cancer and Pancreatic Cancer. New England Journal of Medicine 2026, 394, 1409–1420.

(20) Ma, Z.; Zhou, M.; Shen, Q.; Zhou, J. RAS (ON) Therapies on the horizon to address KRAS Resistance: highlight on a phase III clinical candidate daraxonrasib (RMC-6236). Journal of medicinal chemistry 2025, 68, 12287–12292.

(21) Wang, X.; Allen, S.; Blake, J. F.; Bowcut, V.; Briere, D. M.; Calinisan, A.; Dahlke, J. R.; Fell, J. B.; Fischer, J. P.; Gunn, R. J.; others Identification of MRTX1133, a noncovalent, potent, and selective KRASG12D inhibitor. Journal of medicinal chemistry 2021, 65, 3123–3133.

(22) Drizyte-Miller, K.; Talabi, T.; Somasundaram, A.; Cox, A. D.; Der, C. J.; others KRAS: the Achilles’ heel of pancreas cancer biology. The Journal of Clinical Investigation 2025, 135 .

(23) Miyashita, H.; Hong, D. S. Combining EGFR and KRAS G12C inhibitors for KRAS G12C mutated advanced colorectal cancer. Journal of cancer immunology 2024, 6, 62.

(24) Thatikonda, V.; Lyu, H.; Jurado, S.; Kostyrko, K.; Bristow, C. A.; Albrecht, C.; Alpar, D.; Arnhof, H.; Bergner, O.; Bosch, K.; others Co-targeting SOS1 enhances the antitumor effects of KRASG12C inhibitors by addressing intrinsic and acquired resistance. Nature cancer 2024, 5, 1352–1370.

(25) Janku, F.; Yap, T. A.; Meric-Bernstam, F. Targeting the PI3K pathway in cancer: are we making headway? Nature reviews Clinical oncology 2018, 15, 273–291.

(26) Sunshine, J.; Taube, J. M. Pd-1/pd-l1 inhibitors. Current opinion in pharmacology 2015, 23, 32–38.

(27) Han, D.; Li, A.; Zhu, L.; Zhuang, C.; Zhao, Q.; Zou, Y. Peptide inhibitors targeting Ras and Ras-associated protein–protein interactions. European Journal of Medicinal Chemistry 2024, 279, 116878.

(28) Leshchiner, E. S.; Parkhitko, A.; Bird, G. H.; Luccarelli, J.; Bellairs, J. A.; Escudero, S.; Opoku-Nsiah, K.; Godes, M.; Perrimon, N.; Walensky, L. D. Direct inhibition of oncogenic KRAS by hydrocarbon-stapled SOS1 helices. Proceedings of the National Academy of Sciences 2015, 112, 1761–1766.

(29) Han, D.; Yu, Z.; Zhang, K.; Gai, C.; Zhang, P.; Chai, X.; Zhuo, X.; Zhao, Q.; Zou, Y.; Zhu, L. Design, synthesis, and antitumor activity of stapled peptide inhibitors target-ing the RAS–RAF interactions. European Journal of Medicinal Chemistry 2025, 290, 117568.

(30) Samad, A.; Khurshid, B.; Mahmood, A.; Rehman, A. U.; Khalid, A.; Abdalla, A. N.; Algarni, A. S.; Wadood, A. Identification of novel peptide inhibitors for oncogenic KRAS G12D as therapeutic options using mutagenesis-based remodeling and MD simulations. Journal of Biomolecular Structure and Dynamics 2023, 41, 13425–13437.

(31) Asada, N.; Krebs, C. F.; Panzer, U. Miniproteins may have a big impact: new therapeutics for autoimmune diseases and beyond. Signal Transduction and Targeted Therapy 2024, 9, 298.

(32) Berger, S.; Seeger, F.; Yu, T.-Y.; Aydin, M.; Yang, H.; Rosenblum, D.; Guenin-Macé, L.; Glassman, C.; Arguinchona, L.; Sniezek, C.; others Preclinical proof of principle for orally delivered Th17 antagonist miniproteins. Cell 2024, 187, 4305–4317.

(33) Lu, H.; Xu, H.; Marti, J.; Ma, B.; Faraudo, J. Mechanistic insights into KRas recognition by Src from molecular dynamics simulations. Cell Reports Physical Science 2026, 7, 103681.

(34) Pettersen, E. F.; Goddard, T. D.; Huang, C. C.; Couch, G. S.; Greenblatt, D. M.; Meng, E. C.; Ferrin, T. E. UCSF Chimera—a visualization system for exploratory research and analysis. Journal of computational chemistry 2004, 25, 1605–1612.

(35) Jolliffe, I. T.; Cadima, J. Principal component analysis: a review and recent developments. *Philosophical Transactions of the Royal Society A: Mathematical*, Physical and Engineering Sciences 2016, 374, 20150202.

(36) Frishman, D.; Argos, P. Knowledge-based protein secondary structure assignment. *Proteins: Structure*, Function, and Bioinformatics 1995, 23, 566–579.

(37) Trapl, D.; Spiwok, V. Analysis of the Results of Metadynamics Simulations by meta-dynminer and metadynminer3d. *arXiv preprint arXiv:2009.02241* 2020,

(38) Eyring, H. The Activated Complex in Chemical Reactions. The Journal of Chemical Physics 1935, 3, 107–115.

(39) Dominguez, C.; Boelens, R.; Bonvin, A. M. HADDOCK: a protein-protein docking approach based on biochemical or biophysical information. Journal of the American Chemical Society 2003, 125, 1731–1737.

(40) Valdés-Tresanco, M. S.; Valdés-Tresanco, M. E.; Valiente, P. A.; Moreno, E. gmx MMPBSA: a new tool to perform end-state free energy calculations with GROMACS. Journal of chemical theory and computation 2021, 17, 6281–6291.

(41) Miller III, B. R.; McGee Jr, T. D.; Swails, J. M.; Homeyer, N.; Gohlke, H.; Roitberg, A. E. MMPBSA. py: an efficient program for end-state free energy calculations. Journal of chemical theory and computation 2012, 8, 3314–3321.

(42) Genheden, S.; Ryde, U. The MM/PBSA and MM/GBSA methods to estimate ligand-binding affinities. Expert opinion on drug discovery 2015, 10, 449–461.

(43) Wikipedia contributors. Propagation of uncertainty. https://en.wikipedia.org/wiki/Propagation_of_uncertainty#Example_formulae.

(44) Jo, S.; Kim, T.; Iyer, V. G.; Im, W. CHARMM-GUI: a web-based graphical user interface for CHARMM. Journal of computational chemistry 2008, 29, 1859–1865.

(45) Brooks, B. R.; Brooks III, C. L.; Mackerell Jr, A. D.; Nilsson, L.; Petrella, R. J.; Roux, B.; Won, Y.; Archontis, G.; Bartels, C.; Boresch, S.; others CHARMM: the biomolecular simulation program. Journal of computational chemistry 2009, 30, 1545– 1614.

(46) Lee, J.; Cheng, X.; Jo, S.; MacKerell, A. D.; Klauda, J. B.; Im, W. CHARMM-GUI input generator for NAMD, GROMACS, AMBER, OpenMM, and CHARMM/OpenMM simulations using the CHARMM36 additive force field. Biophysical journal 2016, 110, 641a.

(47) Huang, J.; MacKerell Jr, A. D. CHARMM36 all-atom additive protein force field: Validation based on comparison to NMR data. Journal of computational chemistry 2013, 34, 2135–2145.

(48) Van Der Spoel, D.; Lindahl, E.; Hess, B.; Groenhof, G.; Mark, A. E.; Berendsen, H. J. GROMACS: fast, flexible, and free. Journal of computational chemistry 2005, 26, 1701–1718.

(49) Bussi, G.; Donadio, D.; Parrinello, M. Canonical sampling through velocity rescaling. The Journal of chemical physics 2007, 126 .

(50) Bonomi, M.; Branduardi, D.; Bussi, G.; Camilloni, C.; Provasi, D.; Raiteri, P.; Donadio, D.; Marinelli, F.; Pietrucci, F.; Broglia, R. A.; others PLUMED: A portable plugin for free-energy calculations with molecular dynamics. Computer Physics Communications 2009, 180, 1961–1972.

(51) Tribello, G. A.; Bonomi, M.; Branduardi, D.; Camilloni, C.; Bussi, G. PLUMED 2: New feathers for an old bird. Computer physics communications 2014, 185, 604–613.

(52) Promoting transparency and reproducibility in enhanced molecular simulations. Nature methods 2019, 16, 670–673.

(53) Lu, H.; Marti, J.; Faraudo, J. Probing the Structural Dynamics of the Unbound MAX Protein: Insights from Well-Tempered Metadynamics. Journal of chemical information and modeling 2026, 66, 425–436.

(54) Ge, Y.; Lu, H.; Marti, J. Drugging Pockets at the Surface of c-MYC Oncoproteins Revealed by Well-Tempered Metadynamics. Journal of Chemical Information and Modeling 2026, 66, 14025–14037.

(55) Lu, H.; Hu, Z.; Faraudo, J.; Martí, J. In silico design of a lipid-like compound targeting KRAS4B-G12D through non-covalent bonds. Nanoscale 2023, 15, 19359–19368.

(56) Lu, H.; Martí, J. Long-lasting salt bridges provide the anchoring mechanism of oncogenic kirsten rat sarcoma proteins at cell membranes. The Journal of Physical Chemistry Letters 2020, 11, 9938–9945.

(57) Honorato, R. V.; Trellet, M. E.; Jiménez-García, B.; Schaarschmidt, J. J.; Giulini, M.; Reys, V.; Koukos, P. I.; Rodrigues, J. P.; Karaca, E.; van Zundert, G. C.; others The HADDOCK2. 4 web server for integrative modeling of biomolecular complexes. Nature protocols 2024, 19, 3219–3241.

(58) Sun, Q.; Burke, J. P.; Phan, J.; Burns, M. C.; Olejniczak, E. T.; Waterson, A. G.; Lee, T.; Rossanese, O. W.; Fesik, S. W. Discovery of small molecules that bind to K-Ras and inhibit Sos-mediated activation. Angewandte Chemie International Edition 2012, 51, 6140–6143.

(59) Moghadamchargari, Z.; Shirzadeh, M.; Liu, C.; Schrecke, S.; Packianathan, C.; Russell, D. H.; Zhao, M.; Laganowsky, A. Molecular assemblies of the catalytic domain of SOS with KRas and oncogenic mutants. Proceedings of the National Academy of Sciences 2021, 118, e2022403118.

(60) Case, D. A., et al. AmberTools. Journal of Chemical Information and Modeling 2023, 63, 6183–6191.

(61) Greenacre, M.; Groenen, P. J.; Hastie, T.; d’Enza, A. I.; Markos, A.; Tuzhilina, E. Principal component analysis. Nature Reviews Methods Primers 2022, 2, 100.

(62) Pedregosa, F.; Varoquaux, G.; Gramfort, A.; Michel, V.; Thirion, B.; Grisel, O.; Blondel, M.; Prettenhofer, P.; Weiss, R.; Dubourg, V.; others Scikit-learn: Machine learning in Python. the Journal of machine Learning research 2011, 12, 2825–2830.

(63) Gowers, R. J.; Linke, M.; Barnoud, J.; Reddy, T. J. E.; Melo, M. N.; Seyler, S. L.; Domanski, J.; Dotson, D. L.; Buchoux, S.; Kenney, I. M.; others MDAnalysis: a Python package for the rapid analysis of molecular dynamics simulations; 2019.

(64) Michaud-Agrawal, N.; Denning, E. J.; Woolf, T. B.; Beckstein, O. MDAnalysis: a toolkit for the analysis of molecular dynamics simulations. Journal of computational chemistry 2011, 32, 2319–2327.

(65) Hošek, P.; Spiwok, V. Metadyn View: Fast web-based viewer of free energy surfaces calculated by metadynamics. Computer Physics Communications 2016, 198, 222–229.

(66) Henkelman, G.; Jónsson, H. Improved tangent estimate in the nudged elastic band method for finding minimum energy paths and saddle points. The Journal of chemical physics 2000, 113, 9978–9985.

(67) Humphrey, W.; Dalke, A.; Schulten, K. VMD: visual molecular dynamics. Journal of molecular graphics 1996, 14, 33–38.

(68) Lu, H. Github Repository:. https://github.com/HuixiaLuScienceRocks/Selective_Polypepide_Inhibitor, 2026.

