## Supplementary material for "Structure-Guided Design of a c-Src-Inspired Polypeptide Inhibitor Targeting KRas4B-G12D": SI pdf: polypeptide-SI-v2.pdf

E-mail: huixia.lu@upc.edu


#### Supporting Information Available

The Gaussian kernels employed during the simulation are shown in Figure S1. This figure shows that, as the simulation progresses, the bias potential gradually fills the underlying free energy surface enabling the system to explore the full phase space. A general downward trend in the height of the employed bias is evident, becoming noticeably flatter around 1600 ns, with only minor fluctuations. We now assess the convergence of the free energy calculations. To this end, we employ two widely used and reliable criteria: (1) comparing free energy estimates as a function of each CV at different simulation time, and (2) performing block analysis to estimate the statistical error in the free energy profiles. From the results of Figure S2, we can see that the free energy profile does not change significantly as a function of time, which indicates that the system most likely converged for the two CVs considered in the present study. Since our main interest is the location of the main minima, we can state that in all cases, fully well-converged profiles can be observed around 5000 ns, regardless of the type of CV.

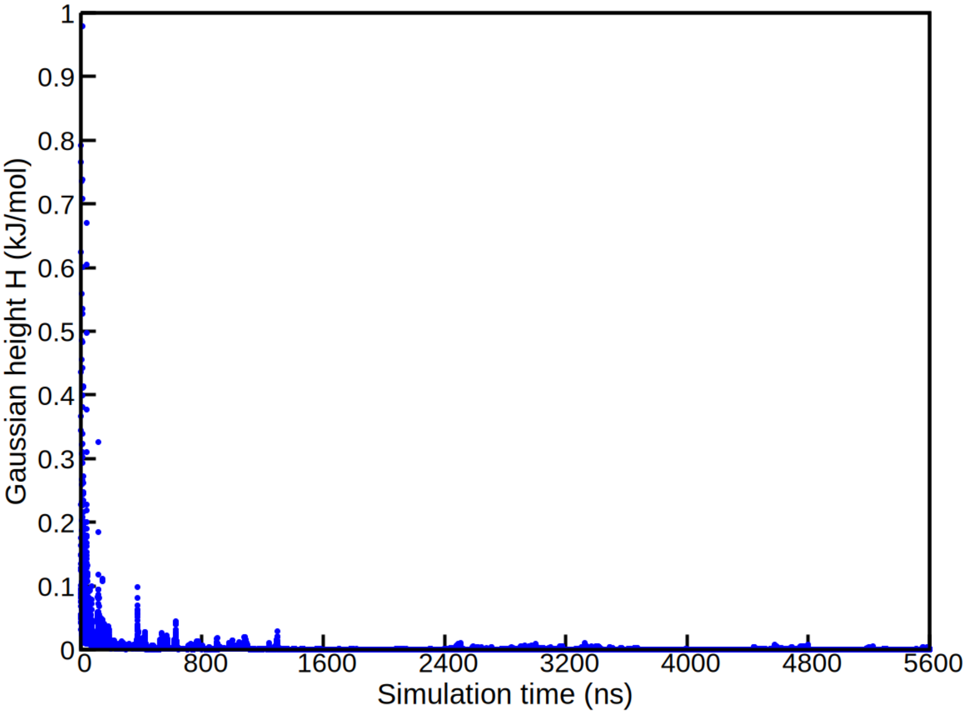



Figure S1: Time-evolution of the Gaussian height H during the overall simulation time of WT-MetaD.

The average error in the free energy profiles is computed and presented in Figure S3. As expected, the errors increase with the block length until they reach a plateau in all cases. The average errors tend to stabilize around 0.23 kJ/mol for *d1* and 0.38 kJ/mol for *d2*, indicating consistent behavior over extended simulation times. Both criteria indicate that the well-tempered metadynamics simulations performed in this study are fully converged. The coordinates of segments along the minimum free-energy path from basin ’A’ to basin ’C’ are presented in Table S1. Figure S4 illustrates the three top-ranked binding poses of the polypeptide-KRas complexes predicted by HADDOCK. Figures S5-S6 show the time evolution of the polypeptide secondary structure during the MD simulations in complex with wild-type (WT) and G12D-mutant KRas4B, respectively. The RMSD profiles of the

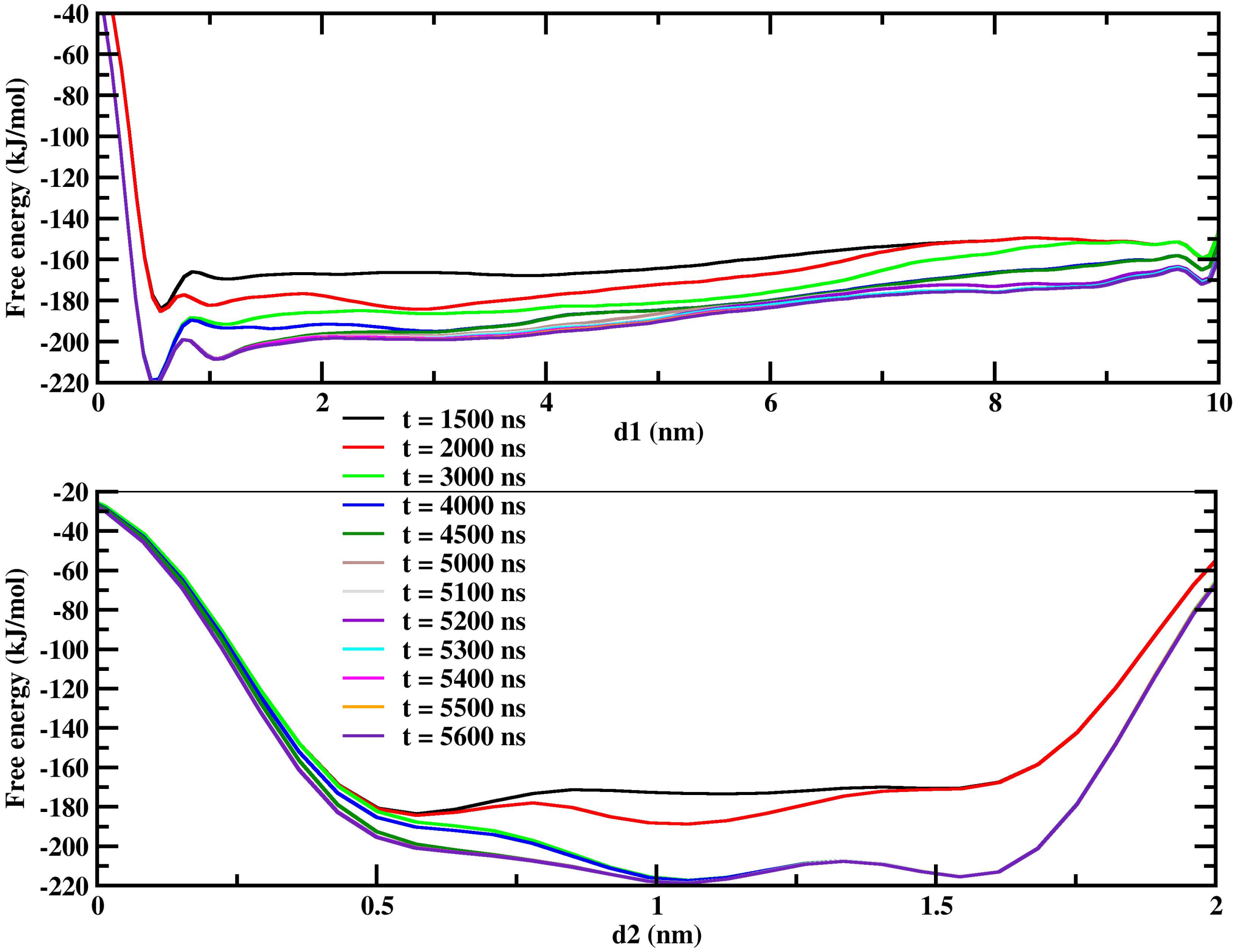


Figure S2: Estimates of the free energy as a function of *d1* and *d2*.

polypeptide throughout the MD simulations for all systems are presented in Figure S7. The estimated binding energies between the mniprotein and KRas for all cases are reported in Figures S8 and S9. The hydrogen-bonds in the free polypeptide structures of States A and C are shown in Figure S10 while the average contact maps of the mniprotein-KRas complex over the last pooled 1500 ns simulation time of all cases are shown in Figure S11.

### References


(1) Valdés-Tresanco, M. S.; Valdés-Tresanco, M. E.; Valiente, P. A.; Moreno, E. gmx_MMPBSA: a new tool to perform end-state free energy calculations with GRO-

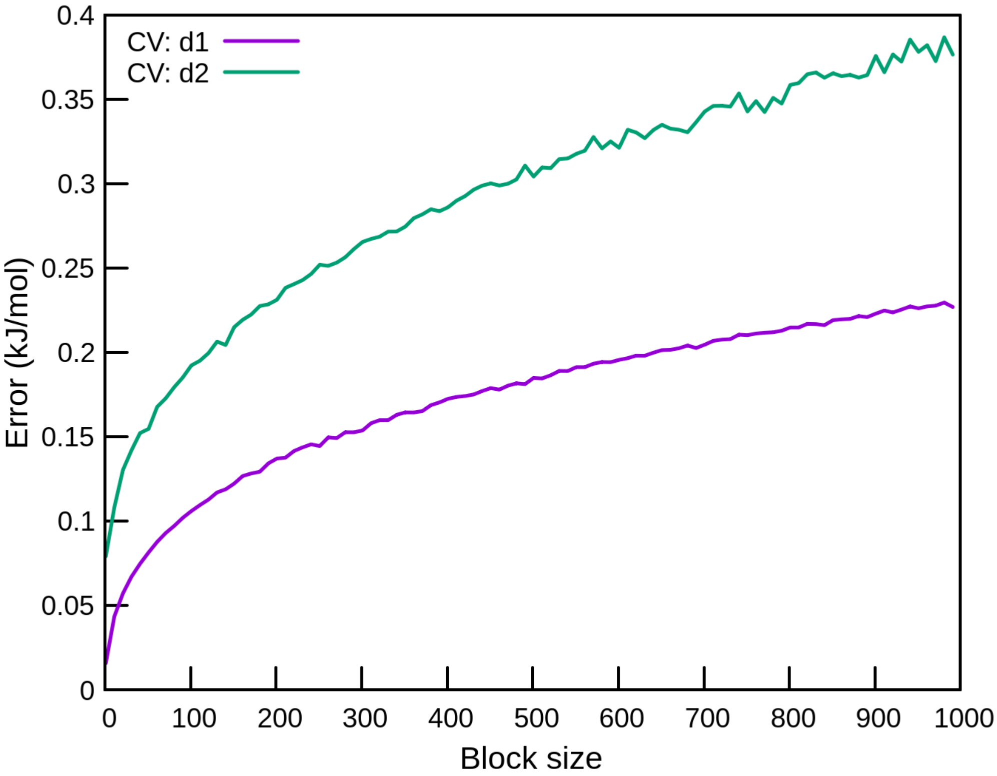


Figure S3: Block analysis profile using *d1* and *d2*.


MACS. *Journal of chemical theory and computation* **2021**, *17*, 6281–6291.

(2) Miller III, B. R.; McGee Jr, T. D.; Swails, J. M.; Homeyer, N.; Gohlke, H.; Roitberg, A. E. MMPBSA. py: an efficient program for end-state free energy calculations. *Journal of chemical theory and computation* **2012**, *8*, 3314–3321.

(3) Pettersen, E. F.; Goddard, T. D.; Huang, C. C.; Meng, E. C.; Couch, G. S.; Croll, T. I.; Morris, J. H.; Ferrin, T. E. UCSF ChimeraX: Structure visualization for researchers, educators, and developers. *Protein science* **2021**, *30*, 70–82.

(4) Michaud-Agrawal, N.; Denning, E. J.; Woolf, T. B.; Beckstein, O. MDAnalysis: a toolkit for the analysis of molecular dynamics simulations. *Journal of computational chemistry* **2011**, *32*, 2319–2327.

(5) Gowers, R. J.; Linke, M.; Barnoud, J.; Reddy, T. J. E.; Melo, M. N.; Seyler, S. L.;

Table S1: Coordinates of segments along the minimum free-energy path from basin 'A' to basin 'C'.

| **Stable states** | **d1 (nm)** | **d2 (nm)** | **free-energy (kJ/mol)** |
| --- | --- | --- | --- |
| Basin A | 0.50 | 1.05 | 0.00 |
| | 0.52 | 1.00 | 2.98 |
| | 0.74 | 0.99 | 17.11 |
| | 0.99 | 0.99 | 16.57 |
| | 1.07 | 0.98 | 13.60 |
| | 1.08 | 0.97 | 12.80 |
| | 1.07 | 0.95 | 12.36 |
| | 1.08 | 0.93 | 11.86 |
| | 1.07 | 0.92 | 11.63 |
| | 1.09 | 0.90 | 11.11 |
| Basin C | 1.05 | 0.88 | 11.09 |


Domanski, J.; Dotson, D. L.; Buchoux, S.; Kenney, I. M.; others *MDAnalysis: a Python package for the rapid analysis of molecular dynamics simulations*; 2019.

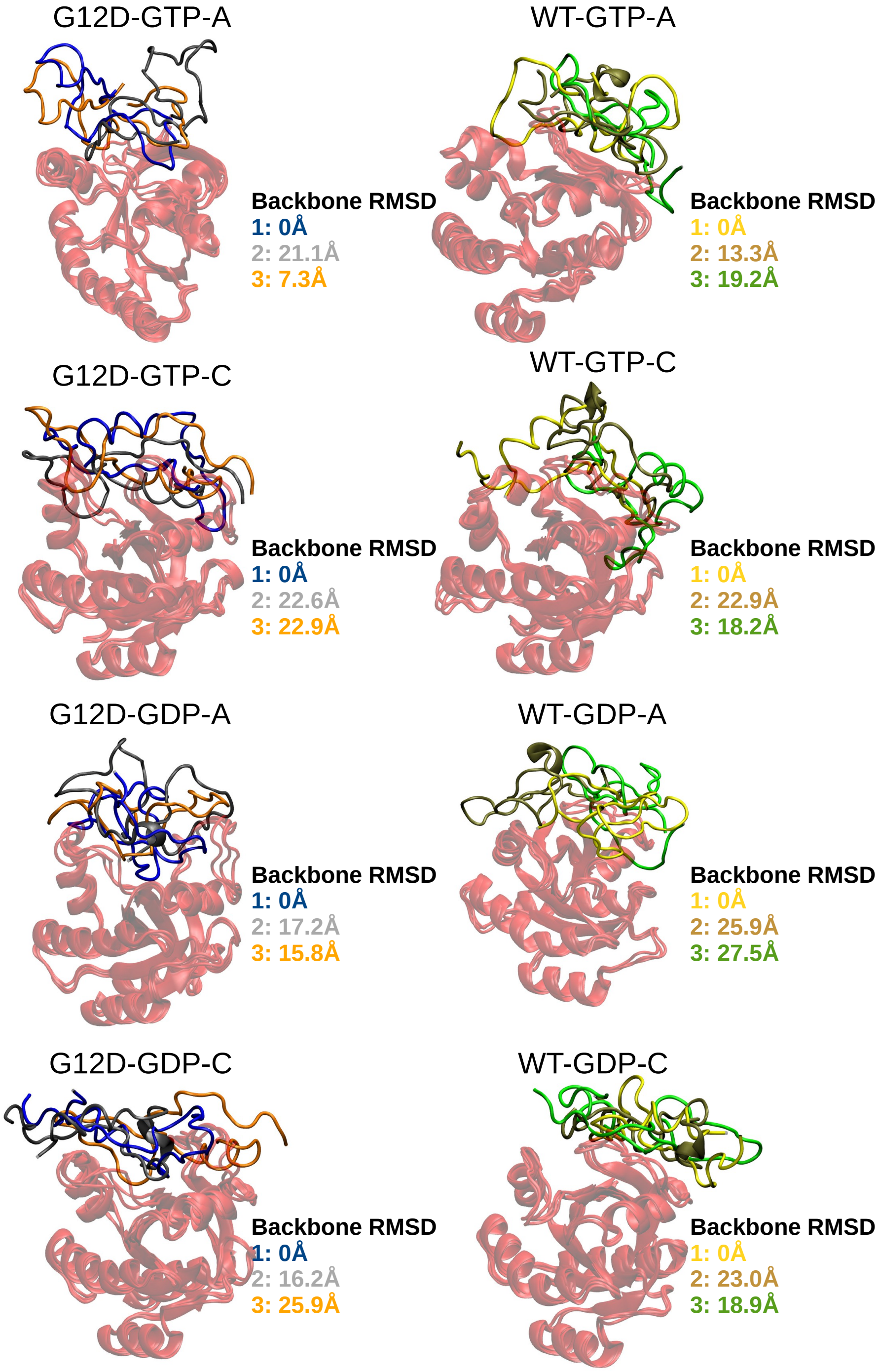


Figure S4: Three top-ranked binding poses (1, 2, and 3) predicted by HADDOCK. The complexes of KRas4B and the proposed polypeptide here were superimposed based on the backbone atoms of KRas, and the RMSDs between the bound polypeptide poses were calculated, taking polypeptide in pose 1 as the reference structure, to highlight differences in their binding locations.

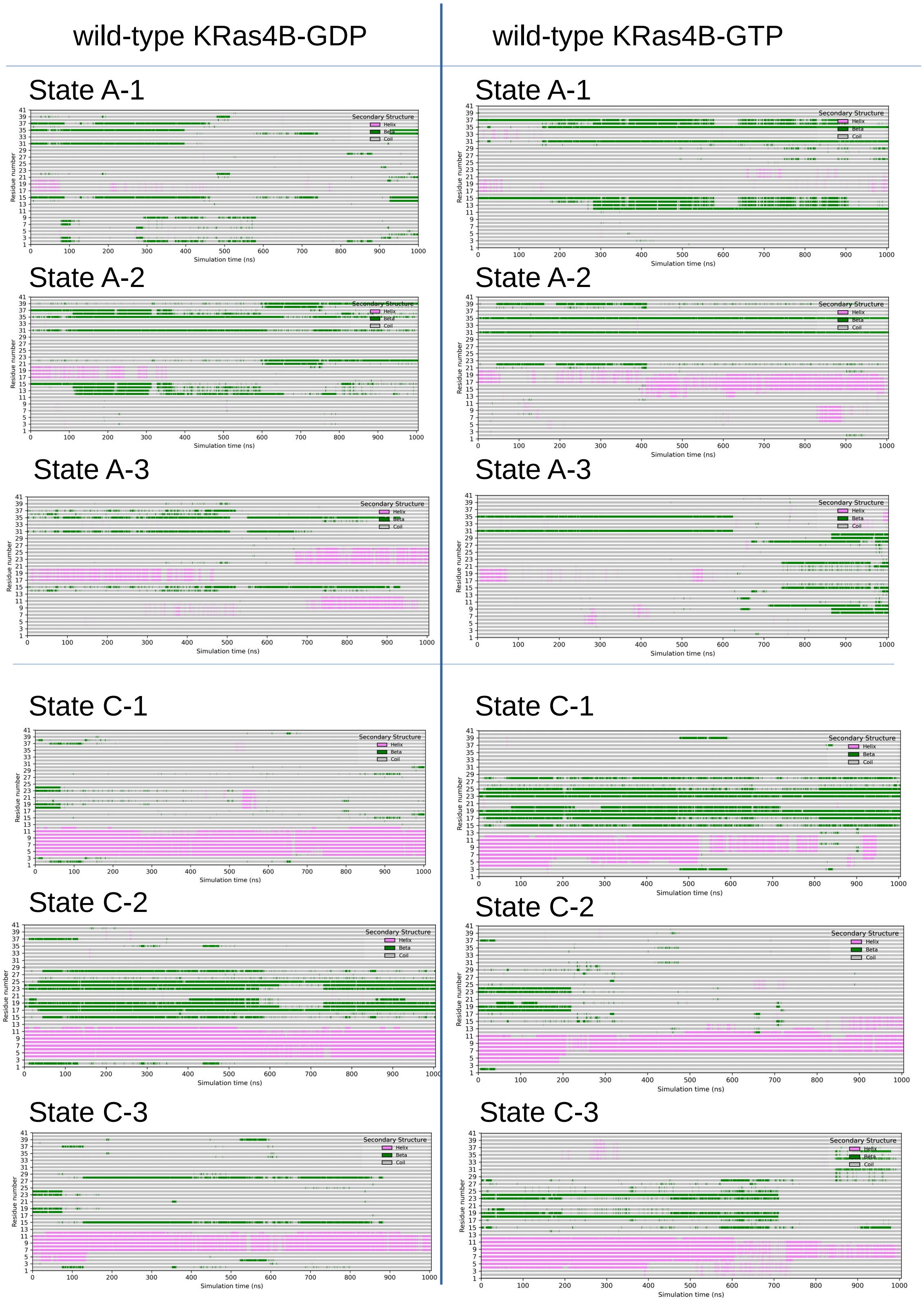


Figure S5: Time evolution of the polypeptide secondary structure throughout the MD simulations in complex with the WT KRas4B in both nucleotide-bound states.

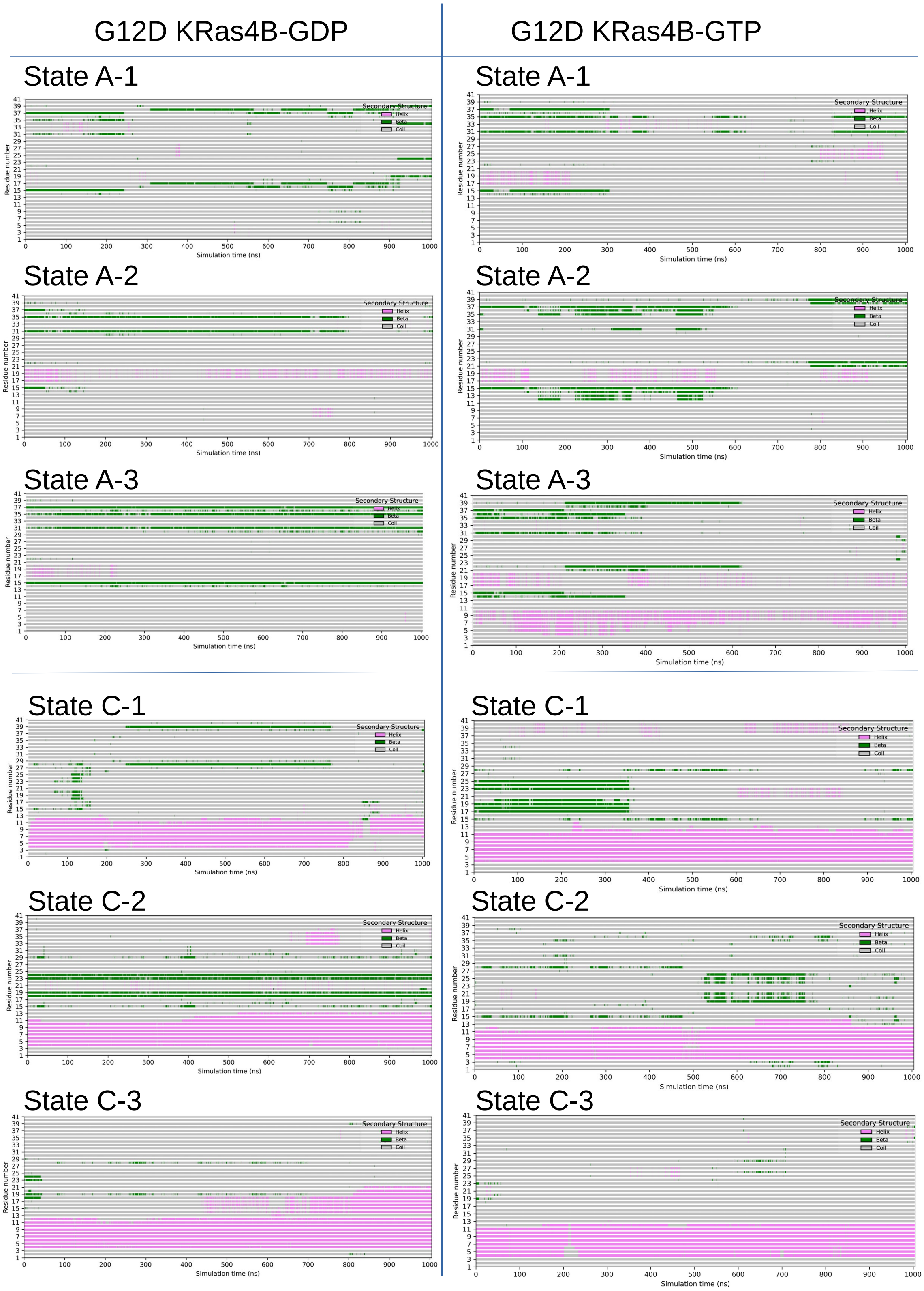



Figure S6: Time evolution of the polypeptide secondary structure throughout the MD simulations in complex with the G12D-mutant KRas4B in both nucleotide-bound states.

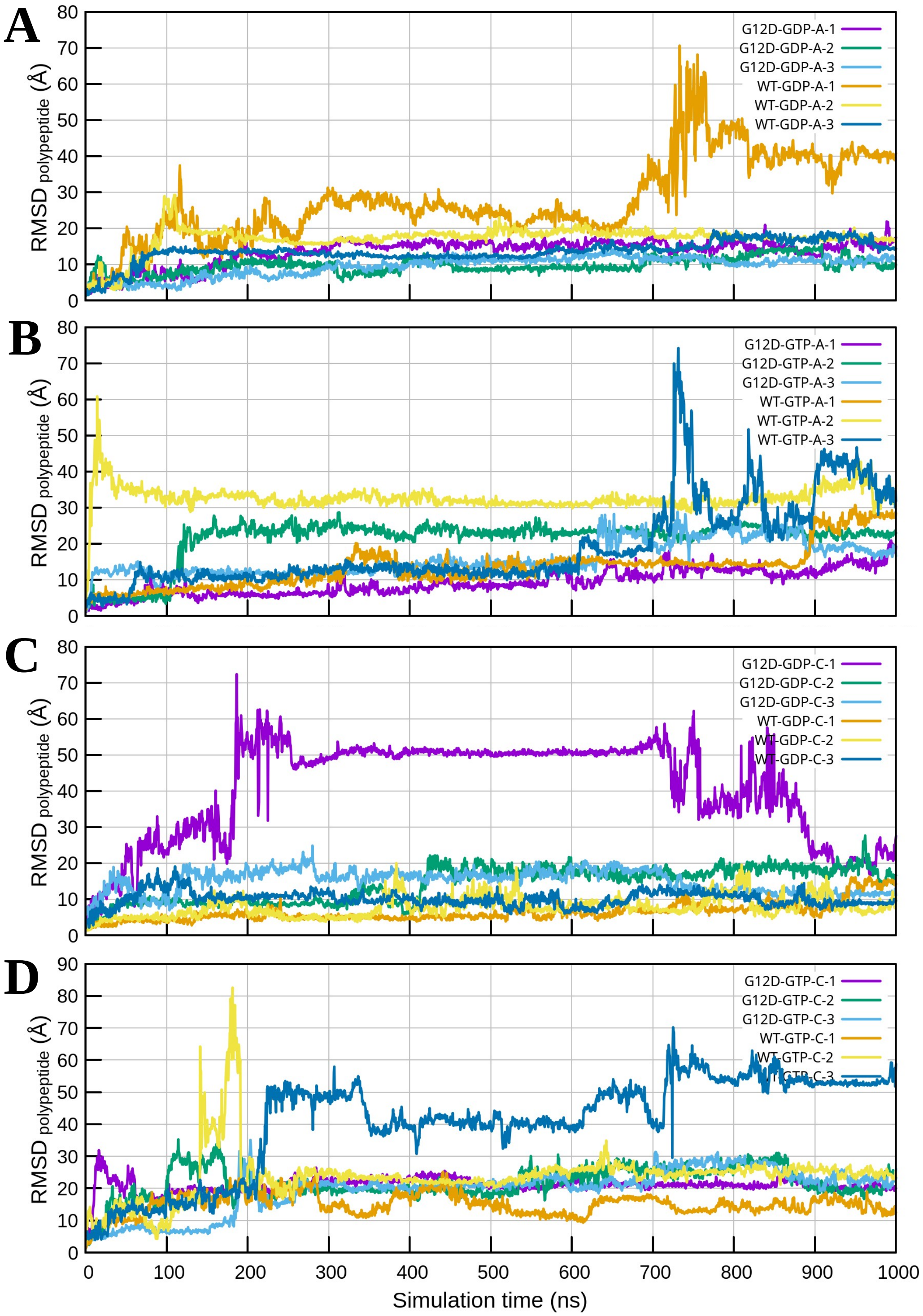


Figure S7: RMSD profiles of the polypeptide over the full MD simulation time, spanning a total of 24 $\mu$s. The RMSD was calculated for the polypeptide after structural alignment of the KRas backbone to the initial reference structure.

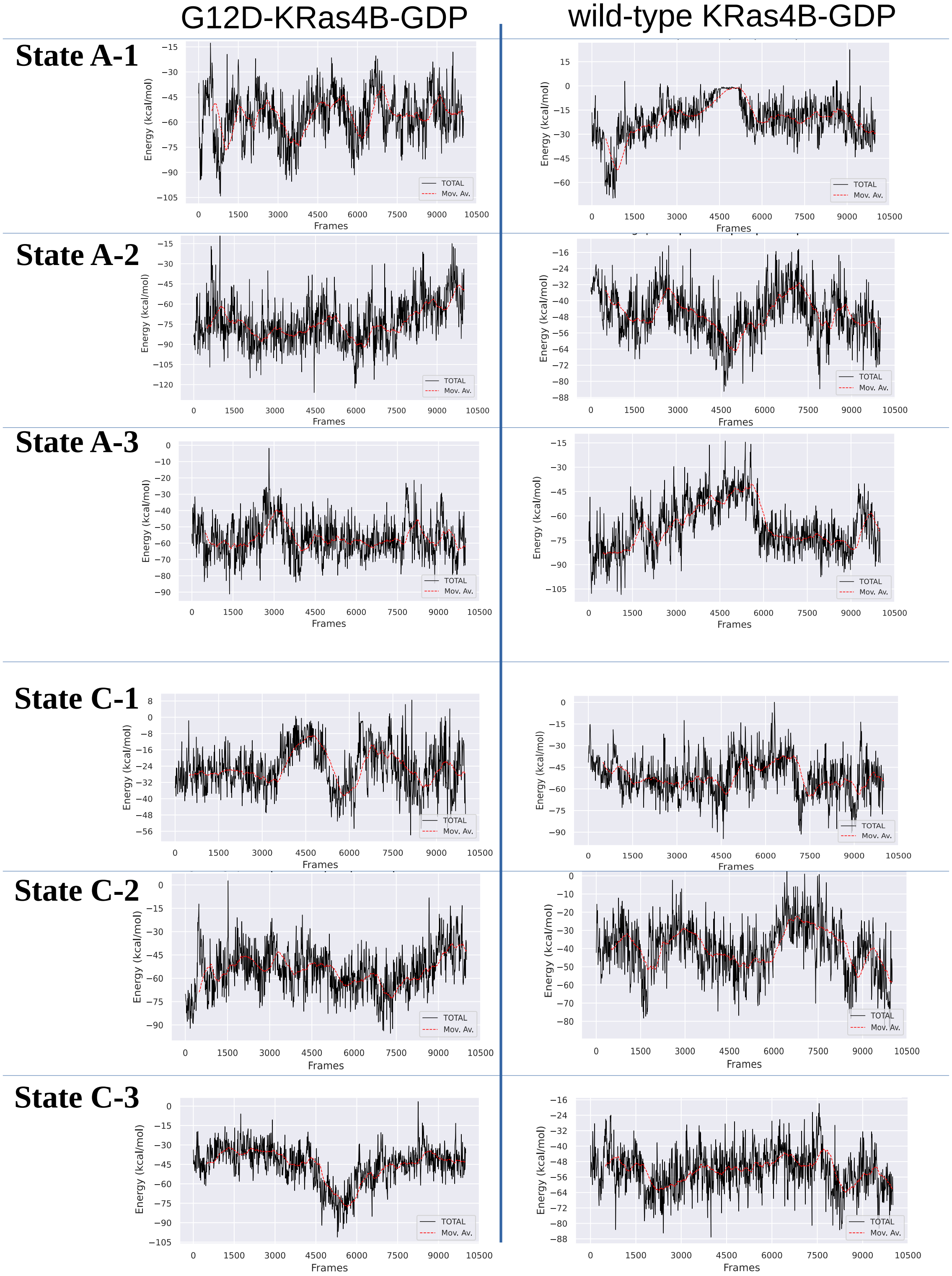


Figure S8: Estimated binding energies calculated using gmx_MMPBSA[1,2] for GDP-bound KRas4B systems over the final 500 ns of the production run.

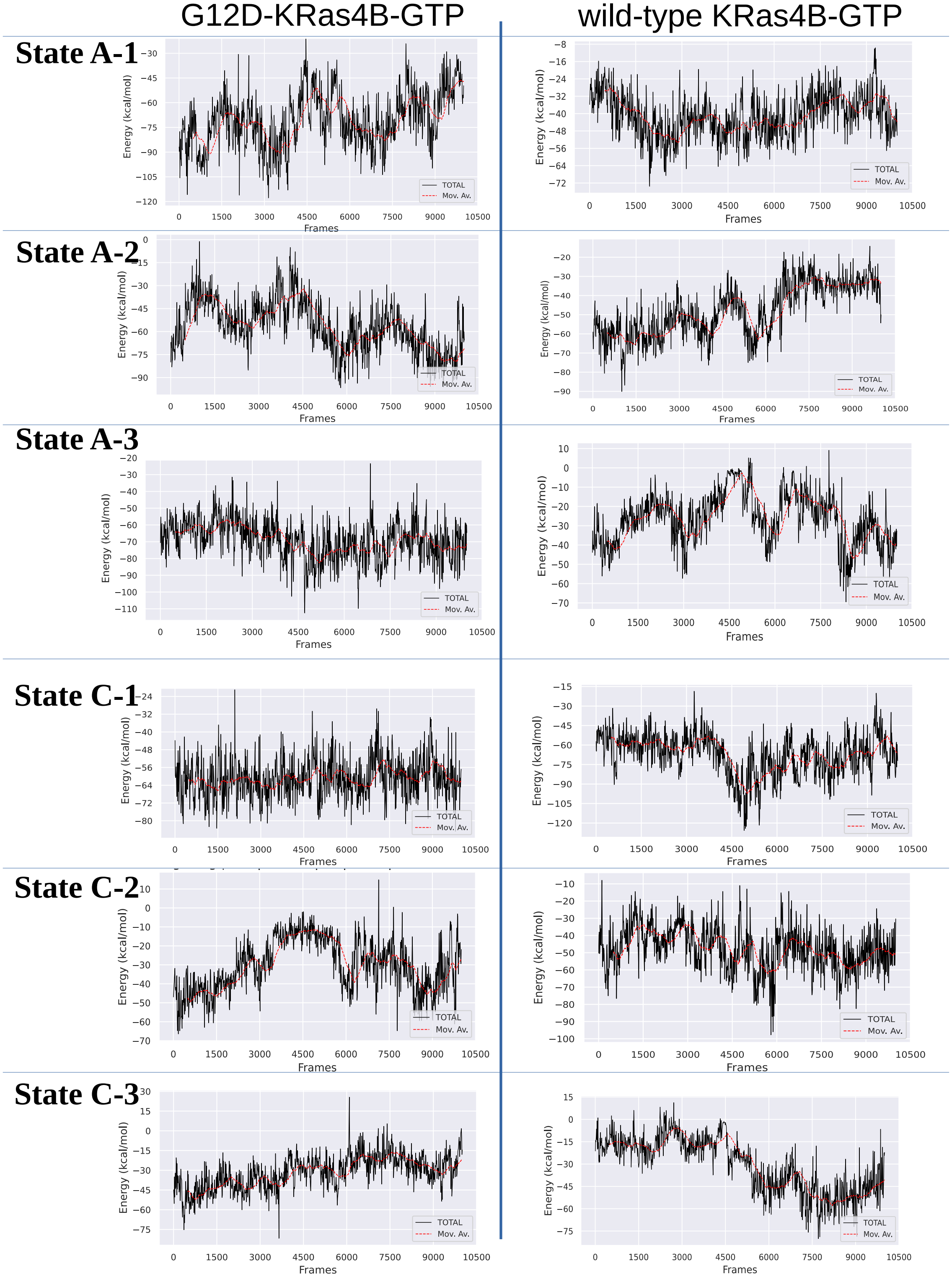


Figure S9: Estimated binding energies calculated using gmx_MMPBSA[1,2] for GTP-bound KRas4B systems over the final 500 ns of the production run.

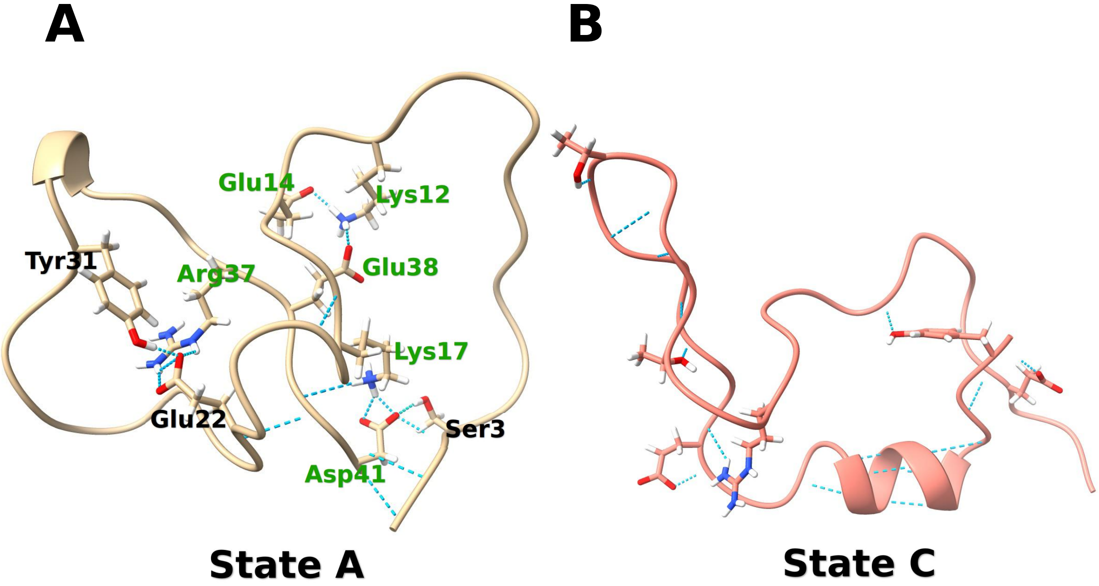


Figure S10: Hydrogen-bonds in the free polypeptide structures of States A and C are depicted in blue, analyzed using UCSF ChimeraX.[3] Residues involved in hydrogen bonding through their side chains are highlighted here.

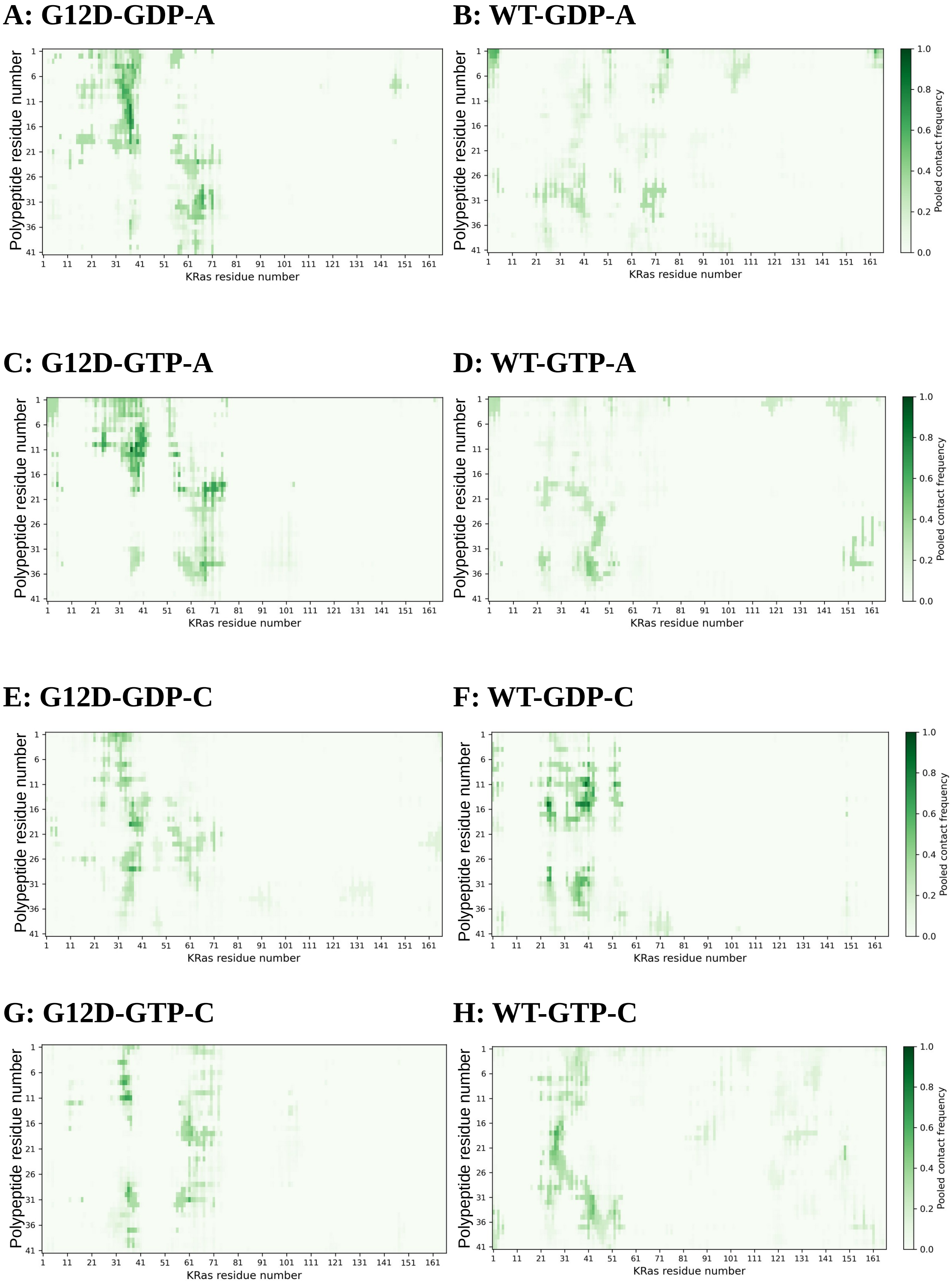


Figure S11: Heavy-atom contact map illustrating the time-averaged KRas-polypeptide interaction, calculated by MDAnalysis v2.1.0[4,5] using an 8 Å distance cutoff over the the final 500 ns of each replica, yielding a total of 1500 ns per system.
